# Visuomotor Coupling Is Associated with Cybersickness During Active and Passive Navigation in Virtual Reality

**DOI:** 10.64898/2026.12.11.773360

**Authors:** Megan H. Goar, Michael Barnett-Cowan

**Affiliations:** Department of Kinesiology and Health Sciences, University of Waterloo, 200 University Avenue West, Waterloo, Ontario, Canada, N2L 3G1

**Keywords:** virtual reality, cybersickness, postural control, visuomotor coupling, sensorimotor integration, balance control, sensory reweighting, user agency

## Abstract

Cybersickness remains a barrier to immersive virtual reality (VR), yet the relationships among active control of virtual self-motion, sensorimotor behaviour, and symptom development remain unclear. We examined whether active control influences cybersickness, visuomotor coupling, and postural sway, and whether these sensorimotor measures relate to nausea severity. Twenty-two participants underwent active and passive VR exposures of up to 14 minutes in counterbalanced sessions while standing on a force plate. Active control increased mean absolute acceleration by 28.9% (p < 0.001) but did not significantly affect cybersickness severity, symptom progression, or presence. Concatenated spectral analyses revealed greater pooled visuomotor coherence during passive VR at 0.25–0.75 Hz, with gain 28–35% lower during active VR at 0.25 and 0.50 Hz. Coherence decreased over time during passive VR (β = −0.00206/min, p = 0.005), although longitudinal mixed-effects models identified no significant condition differences in coherence, postural sway, or their temporal progression. Contrary to our hypothesis, greater mean visuomotor coherence was associated with lower mean nausea severity (β = −21.54, p = 0.038), whereas greater mean postural sway was associated with higher nausea severity (β = 0.378/mm, p = 0.002) in exposure-level mixed-effects models. However, corresponding longitudinal associations were sensitive to random-effects specification. These findings raise the possibility that accommodation to multisensory conflict during VR depends not only on the magnitude of postural sway but also on the organization of postural responses relative to available sensory information. Stronger visuomotor coherence may therefore reflect effective sensorimotor organization rather than maladaptive responsiveness to conflicting visual information.

**New & Noteworthy:** Active control of virtual self-motion did not significantly reduce cybersickness, although pooled visuomotor coupling differed between active and passive exposure. Contrary to expectations, greater mean visuomotor coherence was associated with lower nausea severity, whereas greater mean postural sway was associated with higher nausea severity. These findings suggest that the organization of postural responses relative to visual motion, rather than the magnitude of postural movement alone, may be important for understanding sensorimotor accommodation to multisensory conflict.

## Introduction

Virtual reality (VR) provides immersive, three-dimensional environments with applications across entertainment, education, healthcare, rehabilitation, and training (1–6). Despite these applications, VR can induce cybersickness, a visually induced form of motion sickness characterized by symptoms including nausea, disorientation, headache, eyestrain, and vomiting (4,5,7,8). Susceptibility varies considerably across individuals, with some users tolerating prolonged VR exposure with minimal symptoms while others experience rapid onset of severe sickness (9–11). This variability remains an important barrier to the widespread and inclusive use of VR and highlights the need to better understand the mechanisms underlying cybersickness susceptibility.

Cybersickness is commonly attributed to discrepancies among sensory signals that contribute to self-motion perception, spatial orientation, and postural control. Sensory conflict theory proposes that sickness arises when experienced sensory information differs from predicted sensory consequences, while related accounts emphasize discrepancies in the perceived environmental vertical (8,12,13). In contrast, postural instability theory proposes that sickness develops when individuals are unable to maintain stable postural control in response to changing environmental dynamics (14). Although these theories emphasize different mechanisms, both implicate the processing and integration of sensory information during exposure to visually simulated motion. However, neither fully explains why susceptibility varies so substantially across individuals.

One mechanism that may contribute to individual differences in susceptibility is sensory reweighting, the process by which the central nervous system dynamically adjusts the relative contributions of sensory information to perception and postural control according to its reliability (15–19). Sensory reweighting may be particularly important during VR, where compelling visual self-motion occurs in the absence of corresponding vestibular and somatosensory motion cues (9,10,20,21). Previous work has suggested that a greater capacity to reweight sensory information may be associated with reduced cybersickness susceptibility (9,20). Recent findings suggest that susceptibility may depend not only on the capacity to dynamically reweight sensory information, but also on the relative contribution of different sensory signals before and during exposure. For example, greater baseline vestibulomotor coupling has been associated with greater cybersickness severity, while individuals who developed cybersickness progressively reduced vestibular contributions to postural control during VR exposure (10). Complementary findings from a perceptual orientation task demonstrated that individuals with greater cybersickness susceptibility exhibited lower relative gravity weighting before VR exposure (22). The differing directions of these associations highlight the importance of distinguishing sensory contributions across functional domains and suggest that perceptual cue weighting and sensorimotor coupling may provide complementary insights into individual differences in cybersickness susceptibility.

While vestibular contributions to postural control have been examined in relation to cybersickness, less is known about how individuals couple their postural responses to the visual self-motion information presented during VR. During self-motion, patterns of optic flow across the retina provide information about the direction and dynamics of movement through the environment. However, visual motion is inherently ambiguous, as similar patterns of optic flow can result from movement of the observer or movement of the surrounding environment. Large-field visual motion can therefore evoke compensatory postural responses, as the central nervous system interprets coherent visual motion as evidence of self-motion and generates motor responses to maintain postural stability (23,24).

The relationship between visual motion and postural responses provides a means of quantifying visuomotor coupling during VR exposure. Using linear systems analyses, coherence quantifies the strength of the frequency-specific linear relationship between visual motion and postural responses, while gain reflects the amplitude of the postural response relative to the visual input (25). These measures provide complementary information about visually related postural responses that cannot be obtained from overall postural sway alone, which does not distinguish visually driven responses from other sources of postural variability. Because postural control depends on the integration of visual, vestibular, and somatosensory information, changes in visuomotor coupling may reflect adjustments in the contribution of visual information to postural control through sensory reweighting. Characterizing visual-motion dynamics alongside visuomotor coupling may therefore provide insight into whether changes in visually related postural responses are associated with differences in the visual input or adjustments in sensorimotor control.

Previous research suggests that the relationship between visual information and postural control may be relevant to cybersickness. Weech, Calderon, et al. (20) reported that greater ratios of sway path length between high- and low-amplitude visual oscillations before VR exposure were associated with greater subsequent disorientation and oculomotor discomfort, suggesting that a reduced capacity to downweight visual information may contribute to cybersickness susceptibility. Additionally, Akizuki et al. (26) reported reduced visual dependence for postural control following VR exposure, as indicated by a decrease in the Romberg ratio of postural sway measured with eyes closed relative to eyes open. Although these findings suggest that the modulation of visual contributions to postural control may be relevant to cybersickness, little is known about how visual motion and postural responses are coupled during VR exposure itself. From a sensory conflict perspective, stronger coupling between visual motion and postural responses could reflect a greater influence of visual information that conflicts with vestibular and somatosensory cues, potentially contributing to greater cybersickness severity. Alternatively, stronger coupling could reflect more consistent coordination of postural responses with visually specified self-motion, potentially facilitating sensorimotor accommodation to the altered sensory environment. Thus, the direction of the relationship between visuomotor coherence and cybersickness remains theoretically uncertain.

Much of the existing research has assessed visual dependence or postural responses before and after VR exposure rather than continuously during symptom development. Consequently, it remains unclear whether visuomotor coupling changes over the course of VR exposure and whether differences in coupling are associated with cybersickness severity. Beyond visuomotor coupling, postural sway itself has also been associated with cybersickness, with some studies reporting greater sway in individuals who subsequently develop symptoms (10,27–29). However, this relationship has not been consistently observed (30), suggesting that the association between postural behaviour and cybersickness may depend on the individual, task, and stage of exposure.

One factor that may influence cybersickness is whether users actively control their movement through the virtual environment. A commonly cited example is the driver–passenger effect, whereby individuals who control a vehicle tend to experience less motion sickness than passengers exposed to similar motion (31). One proposed explanation is that active control increases the predictability of motion, allowing users to anticipate the sensory consequences of their actions and potentially reducing sensory conflict. However, evidence that this benefit extends to immersive VR is inconsistent. Some studies have reported no benefit of active control (32,33), while others have shown that differences between active and passive experiences vary with locomotion method (e.g., walking, joystick-controlled movement, or teleportation) and passive-user behaviour (e.g., remaining stationary or looking around; (34)). Furthermore, Séba et al. (2026) reported greater cybersickness during active navigation in older adults, suggesting that the effects of active control may also vary across populations.

The present study examined how active control influences virtual-motion exposure, cybersickness, and sensorimotor responses during immersive VR, with particular emphasis on visuomotor coupling between simulated self-motion and postural behaviour. Participants completed both active and passive conditions of a visually provocative VR rollercoaster task while standing on a force plate. Four complementary aims were examined. First, we determined whether active control altered virtual-motion exposure by comparing mean observer speed and absolute acceleration between conditions, and examined whether following distance during active VR was associated with cybersickness severity. Second, we tested whether active control reduced cybersickness or altered subjective presence relative to passive exposure. Third, we investigated how active control influenced visuomotor coupling, quantified using coherence and gain between simulated self-motion and postural responses. Specifically, we examined condition-dependent differences in visuomotor coupling, changes in coherence over time, and associations between coherence and cybersickness severity, distinguishing differences across exposures from fluctuations within exposures. Finally, we examined whether active control influenced the magnitude and temporal progression of postural sway and whether differences in postural sway across and within exposures were associated with cybersickness severity.

We hypothesized that active control would reduce cybersickness severity relative to passive exposure, reflecting the proposed benefits of self-generated motion for anticipating sensory consequences. We further hypothesized that active control would reduce visuomotor coherence, potentially reflecting a reduced influence of visually simulated self-motion on postural responses when participants could regulate their movement. Drawing on sensory conflict and sensory reweighting frameworks, we predicted that greater visuomotor coherence would be associated with increased cybersickness severity, as stronger coupling between visual motion and postural responses was expected to reflect a greater influence of visual information conflicting with vestibular and somatosensory cues. We also hypothesized that visuomotor coherence would decrease over time during VR exposure, potentially reflecting adjustments in sensorimotor responses to sustained sensory conflict. Finally, we predicted that greater postural sway would be associated with increased cybersickness severity.

## Methods

### Participants

Twenty-two neurotypical adults (11 female, 11 male) between 18 and 49 years of age were recruited to participate in the study. Participants were required to have normal or corrected-to-normal vision and were excluded if they reported neurological or orthopaedic conditions that could affect their ability to complete the experimental task. Visual acuity was assessed using a Snellen eye chart, with acuity worse than 20/30 used as an exclusion criterion. All participants provided written informed consent before participating. The study was approved by the University of Waterloo Research Ethics Board (REB #48479).

A sensitivity power analysis was conducted to characterize the effect sizes detectable with the available sample. Given the within-participant experimental design, a two-tailed paired-samples *t*-test with an α level of 0.05 and a target power of 0.80 indicated that a sample of 22 participants was sufficient to detect a standardized within-participant effect size of Cohen’s *d*z = 0.63. This effect size is comparable in magnitude to previously observed within-participant changes in vestibulomotor coherence following VR exposure (Cohen’s d□= 0.61; (10)). Although the previous study examined a different sensory modality and experimental contrast, these findings provide a relevant benchmark for the magnitude of within-participant effects on sensorimotor coupling during VR-related sensory conflict. The present sample therefore provided sensitivity to moderate-to-large paired effects, although smaller effects may not have been reliably detected.

### Experimental design and procedure

Participants completed two experimental sessions separated by at least two days. A within-subject design was used in which each participant completed one active and one passive VR condition, with condition order counterbalanced across participants. In both conditions, participants experienced the same virtual environment while standing on a force plate.

At the beginning of both experimental sessions, participants completed the Simulator Sickness Questionnaire (SSQ; (36)) to assess baseline symptoms, followed by approximately 2 minutes of familiarization with the virtual task on a desktop monitor. During familiarization, participants practiced using the controller to regulate their movement and follow a lead object along the virtual trajectory. Familiarization with the control mapping was provided in both sessions, regardless of the experimental condition.

During VR exposure, participants were instructed to remain standing but were otherwise permitted to respond naturally to the virtual motion. Cybersickness symptoms were assessed periodically throughout the exposure using separate ratings of nausea and oculomotor discomfort, as described below. Following VR exposure, participants completed the SSQ and a measure of presence (IPQ; (37)).

### Virtual Reality Task and Conditions

Participants completed a visually provocative VR task adapted from the large virtual environment of the VR sickness benchmark developed by Rouhani et al. (38). The task consisted of simulated self-motion along a continuous figure-eight trajectory through a nighttime, snow-covered virtual environment. The virtual environment incorporated visual features, including falling snow, illuminated track markers, and surrounding buildings, designed to enhance optic flow and the perception of self-motion. The virtual path was approximately 468 m in length, spanning approximately 156 m and 55 m along the horizontal axes, with a vertical displacement range of approximately 23.4 m. The trajectory incorporated repeated changes in forward velocity and vertical position, producing alternating periods of acceleration and deceleration and visually simulated upward and downward motion. A visible lead object (“follow-me” object) travelled along the predefined trajectory and provided a reference for participants’ movement through the environment. The lead object was present in both the active and passive conditions and followed an identical motion profile across conditions.

In the active condition, participants controlled their forward velocity using the thumbstick of a handheld controller and were instructed to follow the lead object as closely as possible. Although participants could regulate their progression along the trajectory, the spatial path itself was predefined. Forward velocity was constrained within a predetermined range, such that participants could neither come to a complete stop nor move backwards. Thus, active control allowed participants to regulate the timing and velocity of their movement without altering the route or direction of travel through the virtual environment.

In the passive condition, participants did not control their movement. Instead, they travelled automatically along the same predefined trajectory according to a fixed velocity profile, which varied sinusoidally between approximately 0 and 46.8 m/s at approximately 0.2 Hz. The lead object was visible in both conditions and followed an identical motion trajectory, providing a consistent visual reference across active and passive exposures. The velocity parameters were designed to produce comparable overall travel speeds between conditions while allowing participants to regulate their velocity during active exposure.

The VR environment was presented using a Meta Quest 3 head-mounted display operating at 72 Hz. During VR exposure, participants stood in socks with their feet approximately shoulder-width apart on a Bertec force plate (model 4060 05; Bertec, Columbus, OH), with their arms positioned comfortably at their sides except when using the controller during the active condition. A researcher remained beside the participant throughout the exposure to ensure safety.

### Cybersickness and Presence Measures

Cybersickness symptoms were assessed using verbal ratings obtained before and throughout VR exposure and questionnaires administered before and after exposure. Two separate symptom-specific ratings adapted from the Fast Motion Sickness Scale (FMS; (3)) were used to assess nausea (FMS-N) and oculomotor discomfort (FMS-O) (39). Whereas the original FMS provides a single rating of overall motion sickness severity, the present study used separate ratings to distinguish nausea-related symptoms from visual and oculomotor discomfort. FMS-N assessed the severity of nausea, while FMS-O assessed symptoms of visual discomfort, such as eyestrain and difficulty focusing. Both scales ranged from 0 (no symptoms) to 20 (severe symptoms), allowing the two symptom categories to be monitored independently throughout exposure.

Baseline FMS-N and FMS-O ratings were obtained immediately before VR exposure, followed by verbal ratings every 30 s during the first 2 minutes of exposure and every minute thereafter. VR exposure continued for up to 14 minutes but was terminated early if a participant requested to stop, reached a rating of 15 on either FMS-N or FMS-O, or could no longer safely continue. Peak FMS-N and FMS-O scores were calculated separately for each condition to quantify maximum nausea and oculomotor symptom severity during exposure. Both measures were used to examine condition differences and symptom progression, whereas FMS-N was additionally used as the primary symptom outcome in analyses examining associations between cybersickness, visuomotor coupling, and postural sway.

The Simulator Sickness Questionnaire (SSQ) was administered immediately before and following each VR exposure. The SSQ consists of 16 symptoms rated according to severity and provides scores for nausea, oculomotor, and disorientation subscales, as well as a total sickness score. Change scores were calculated by subtracting pre-exposure scores from post-exposure scores for each subscale and the total SSQ score.

Following each VR exposure, participants completed the 14-item Igroup Presence Questionnaire (IPQ) to assess their subjective sense of presence within the virtual environment. Responses were recorded on a seven-point scale ranging from −3 to +3, with negatively keyed items reverse-scored. Item scores were summed to obtain an overall presence score, with higher scores indicating greater subjective presence.

### Virtual-Motion and Control-Behaviour Measures

Virtual-motion data were recorded throughout each VR exposure from the observer’s position within the virtual environment. Observer position was expressed in metres (m) within the virtual coordinate system, with observer speed and acceleration expressed in m/s and m/s², respectively. Observer speed and absolute acceleration were calculated from the recorded position data to characterize the motion experienced by participants in each condition. Absolute acceleration was used to capture the overall magnitude of changes in motion irrespective of whether participants were accelerating or decelerating. Mean observer speed and mean absolute acceleration were calculated across each exposure for comparison between the active and passive conditions.

In the active condition, control behaviour was additionally quantified using the participant’s position relative to the lead “follow-me” object. Relative position was calculated as the difference between the lead object’s and participant’s progress along the rollercoaster track, expressed in percentage points of total track completion. This calculation accounted for the continuous looping of the track, with positive values indicating that the participant was behind the lead object and negative values indicating that the participant was ahead. Mean relative position was calculated across each active exposure and subsequently examined in relation to peak cybersickness severity. This measure characterized participants’ tendency to remain ahead of or behind the lead object rather than the overall magnitude of tracking error.

### Postural Data Acquisition and Processing

Postural responses were recorded throughout each VR exposure using the force plate. Force-plate signals were sampled at 1024 Hz using LabVIEW and a National Instruments data-acquisition system. Centre-of-pressure (CoP) displacement in the anterior–posterior (AP) and mediolateral (ML) directions was calculated in metres and processed in MATLAB. VR exposure was initiated concurrently with a synchronization pulse recorded by the force-plate acquisition system. This pulse was subsequently used to temporally align the virtual-motion and force-plate recordings in MATLAB. CoP signals were low-pass filtered at 10 Hz using a fourth-order, dual-pass Butterworth filter. For analyses relating postural responses to virtual motion, CoP signals were subsequently downsampled from 1024 Hz to 32 Hz. Virtual observer position data recorded in Unity at 72 Hz were resampled to 32 Hz using MATLAB’s resample function with a rational resampling factor of 4/9, which incorporated finite impulse response (FIR) anti-aliasing filtering and compensation for filter delay. The virtual-motion recordings were truncated to match the length of the corresponding CoP recordings. The resulting common sampling frequency of 32 Hz was sufficient to characterize the low frequency visuomotor responses of interest, which were examined primarily between 0.25 and 1.00 Hz.

Postural sway was quantified using the root-mean-square (RMS) displacement of AP-CoP, consistent with the direction of postural responses examined in the visuomotor coupling analyses. The VR exposure was divided into seven consecutive 2-minute windows, corresponding to time points centred at 1, 3, 5, 7, 9, 11, and 13 minutes. Within each window, the mean AP-CoP position was removed, and RMS displacement was calculated from the mean-centred signal. AP-CoP RMS values and corresponding regression coefficients were converted to millimetre-based units for reporting and visualization. These values were used to examine changes in postural sway over time and its relationship with cybersickness severity.

### Visuomotor Coupling Analysis

Visuomotor coupling and gain were quantified using frequency-domain analyses between simulated self-motion and postural responses. The observer’s vertical position within the virtual environment (Observer Y), reflecting upward and downward movement along the rollercoaster track, was used as the input signal, and anterior–posterior centre-of-pressure (AP-CoP) displacement was used as the output signal. Following inspection of coherence spectra across virtual-motion and postural-response axes, the Observer Y and AP-CoP pairing was selected for analysis because it exhibited the strongest visuomotor coherence. Analyses were performed using NeuroSpec 2.0 in MATLAB.

Coherence ranges from 0 to 1 and reflects the strength of the linear relationship between the input and output signals at each frequency, whereas gain represents the amplitude of the postural response relative to the amplitude of the virtual-motion input. Coherence was calculated as follows:

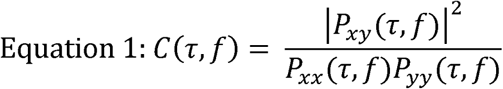

where *P_xy_* (*τ, f*) represents the cross-spectral density between the input and output signals, and *P_xx_* (*τ, f*) and *P_yy_* (*τ, f*) represent their respective autospectral densities.

To examine changes in visuomotor coupling over the course of VR exposure, Observer Y and AP-CoP signals were divided into seven consecutive 2-minute windows, corresponding to time points centred at 1, 3, 5, 7, 9, 11, and 13 minutes. Coherence was estimated using non-overlapping 4-second spectral segments, providing a frequency resolution of 0.25 Hz. Two-minute analysis windows were selected to provide sufficient segments for spectral averaging while maintaining temporal resolution to examine changes in visuomotor coupling throughout VR exposure. Coherence values at 0.25, 0.50, 0.75, and 1.00 Hz were averaged to obtain a single coherence measure for each 2-minute window. This frequency range was selected following inspection of the coherence spectra, which indicated that visuomotor coupling was strongest at low frequencies. These windowed coherence values were used to examine changes in visuomotor coupling over time and its longitudinal relationship with cybersickness symptoms.

To characterize visuomotor coupling across the full exposure, Observer Y and AP-CoP signals were additionally concatenated across participants separately for the active and passive conditions. Participants who did not complete the full VR exposure (participants 1 and 14) were excluded from this analysis, resulting in 20 participants per condition. For each participant, both signals were truncated to an identical length of 26,880 samples, corresponding to the first 14 minutes of VR exposure at 32 Hz. Prior to concatenation for coherence analysis, each signal was independently mean-centred and normalized by its RMS amplitude. This procedure standardized signal amplitudes across participants, reducing the influence of between-participant differences in signal magnitude on the concatenated spectral estimates. The normalized signals were then concatenated within each condition, and coherence spectra were calculated. Differences between the pooled coherence spectra were evaluated using the difference-of-coherence (DOC) approach, with confidence limits calculated according to Halliday et al. (1995). These limits were used to characterize frequency-specific differences in the concatenated signals rather than to test whether condition effects were consistent across individual participants.

For gain analysis, the original, non-normalized Observer Y and AP-CoP signals were concatenated separately to preserve their relative amplitudes and the physical scaling of the input–output relationship. Gain was estimated using NeuroSpec’s system identification procedure as the magnitude of the frequency-domain transfer function between virtual motion and postural responses. Because both Observer Y and AP-CoP displacement were expressed in metres, linear gain was dimensionless (m/m), representing the amplitude of postural displacement per unit amplitude of virtual observer displacement at each frequency. Gain was subsequently expressed on a base-10 logarithmic scale. Gain was calculated as follows:

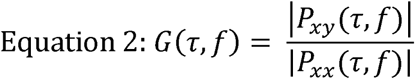

where the transfer function describes the frequency-dependent relationship between the virtual-motion input and postural-response output.

Gain spectra were calculated separately for each condition and interpreted at frequencies exhibiting significant coherence. Differences in pooled gain were identified where the corresponding pointwise 95% confidence limits did not overlap. At these frequencies, percentage differences between conditions were calculated after back-transforming the logarithmic gain estimates to linear gain.

### Statistical Analysis

Statistical analyses were conducted separately for each study aim, with statistical significance set at *p* < 0.05. Linear mixed-effects models were used to account for repeated observations within participants and, where applicable, individual VR exposures. Candidate random-effects structures were compared using maximum likelihood estimation and model fit criteria, including the Akaike information criterion (AIC) and Bayesian information criterion (BIC). Fixed-effect estimates from selected models were obtained using restricted maximum likelihood estimation, while likelihood-ratio tests comparing models with different fixed-effects structures were conducted using maximum likelihood estimation. Sensitivity analyses were performed to evaluate the consistency of findings across alternative model specifications.

The primary analyses were hypothesis-driven and examined the effects of active versus passive control on cybersickness, visuomotor coherence, and postural sway, as well as associations between sensorimotor measures and cybersickness severity. Additional exploratory analyses were conducted to characterize frequency-specific differences in visuomotor coupling and associations between control behaviour and cybersickness. The frequency range used to quantify visuomotor coherence (0.25–1 Hz) was selected following inspection of the coherence spectra, where visuomotor coupling was most prominent, rather than being specified a priori. Sensitivity analyses examined the robustness of findings to alternative temporal and random-effects model specifications.

For Aim 1, mean observer speed and mean absolute acceleration were compared between active and passive VR using paired-samples *t*-tests. Within the active condition, the association between mean relative position and peak FMS-N was assessed using Spearman’s rank correlation due to the skewed distribution of mean relative position.

For Aim 2, separate linear mixed-effects models were used to compare cybersickness and presence between active and passive VR while accounting for repeated measurements within participants and session order. Peak FMS-N, peak FMS-O, total SSQ change, each SSQ subscale change score (Nausea, Oculomotor, and Disorientation), and total IPQ score were analyzed as separate dependent variables. Each model included condition and session as fixed effects and participant as a random intercept.

To examine the temporal progression of cybersickness during VR exposure, additional linear mixed-effects models were fitted separately for FMS-N and FMS-O scores collected throughout each exposure. All available ratings obtained during VR exposure were retained at their original measurement times, including the additional ratings at 0.5 and 1.5 minutes. These models accounted for repeated observations within participants and accommodated unequal numbers of observations resulting from early termination of VR exposure. Condition, time, the Condition × Time interaction, and session were included as fixed effects. Time was modelled as a continuous variable using the actual measurement times and centred at 7 minutes, thereby accommodating unequal intervals between symptom ratings. Alternative random-effects structures were compared using maximum likelihood estimation and Akaike and Bayesian information criteria (AIC and BIC). The selected models included participant-specific random intercepts and correlated random intercepts and time slopes for each exposure. Fixed-effect estimates were obtained using restricted maximum likelihood estimation, and Condition × Time interactions were evaluated using likelihood-ratio tests comparing nested models fitted using maximum likelihood.

Because changes in cybersickness symptoms may not follow a constant rate throughout VR exposure, quadratic time terms were examined to assess potential nonlinear symptom trajectories. Models incorporating time squared and its interaction with condition were compared with the corresponding linear models using likelihood-ratio tests. For FMS-N, additional sensitivity analyses examined an alternative random-effects covariance structure in which the exposure-specific random intercept–slope covariance was constrained to zero, as well as the influence of excluding participants who terminated VR exposure early.

For Aim 3, changes in visuomotor coherence over time were examined using linear mixed-effects models with condition, time, the Condition × Time interaction, and session included as fixed effects. Time was modeled continuously using the midpoint of each 2-minute analysis window and centred at 7 minutes. Alternative random-effects structures were compared, including participant-specific random intercepts and slopes, as well as models incorporating exposure-specific random intercepts and slopes. Models were compared using maximum likelihood estimation and AIC and BIC. The model incorporating random intercepts for participants and individual VR exposures nested within participants provided the best fit and was retained for subsequent analyses. Fixed-effect estimates were obtained using restricted maximum likelihood estimation, and the Condition × Time interaction was additionally evaluated using a likelihood-ratio test with maximum likelihood estimation. To assess potential nonlinear changes in coherence, models incorporating quadratic time and Condition × Time² terms were compared with the corresponding linear models using likelihood-ratio tests. The linear and quadratic condition interactions were also evaluated jointly to assess whether temporal changes differed between conditions. A sensitivity analysis was performed with time treated as a categorical variable to assess whether temporal patterns not adequately represented by linear or quadratic trends affected the conclusions. Follow-up contrasts between conditions at individual time points were corrected for multiple comparisons using the Holm procedure. All available observations were retained, including partial data from participants who terminated VR exposure early.

To complement the longitudinal analysis of visuomotor coherence, frequency-specific differences in visuomotor coupling across the full VR exposure were characterized using exploratory concatenated spectral analyses of coherence and gain. Visuomotor gain was examined only in the concatenated analyses because coherence frequently fell below the significance threshold within individual 2-minute analysis windows, limiting the interpretation of individual gain estimates. Differences in coherence between active and passive conditions were evaluated using difference-of-coherence analysis, while differences in gain were characterized descriptively using pointwise 95% confidence limits at frequencies where coherence was significant in both conditions. Because signals were concatenated across participants, these analyses characterized pooled spectral differences without explicitly accounting for between-participant variability or the repeated-measures structure of the study. Concatenated analyses were restricted to participants who completed both VR exposures to ensure equal contributions of spectral segments across participants and conditions.

For analyses examining the relationships between FMS-N and visuomotor coherence or postural sway, FMS-N ratings were averaged within each corresponding 2-minute analysis window. The first window (0–2 min) included ratings obtained at 0.5, 1, 1.5, and 2 minutes, whereas subsequent windows included ratings obtained at the two corresponding minute marks. Baseline ratings were excluded, and missing observations following early termination were not imputed. For exposure-level analyses, FMS-N and the corresponding sensorimotor measure were averaged across all available analysis windows within each participant-condition exposure. Sensitivity analyses restricted to complete exposures were performed for the longitudinal models to assess whether unequal exposure durations influenced the estimated associations.

To examine the association between visuomotor coherence and cybersickness, an exposure-level linear mixed-effects model was fitted with mean FMS-N as the dependent variable and mean trial coherence, condition, and session as fixed effects, with participant included as a random intercept to account for repeated exposures. Mean trial coherence was calculated by averaging coherence across available 2-minute windows within each participant-condition exposure.

A complementary longitudinal linear mixed-effects analysis was used to distinguish associations related to differences in overall visuomotor coupling between exposures from those related to fluctuations within an exposure. Coherence was decomposed into mean trial coherence and within-trial coherence deviations, calculated by subtracting each exposure’s mean coherence from its corresponding window-level values. FMS-N was included as the dependent variable, with mean trial coherence, within-trial coherence deviations, condition, session, and time included as fixed effects. The original longitudinal model incorporated participant-specific correlated random intercepts and time slopes. An alternative model additionally incorporated exposure-specific random intercepts to account for clustering of repeated observations within individual VR exposures. The random-effects structures were compared using model fit criteria, and associations were examined across both specifications to assess their sensitivity to the treatment of within-exposure dependence. An additional sensitivity analysis restricted the original longitudinal model to complete exposures to examine whether early termination influenced the estimated associations.

For Aim 4, changes in AP-CoP RMS over time were examined using linear mixed-effects models with condition, time, the Condition × Time interaction, and session included as fixed effects. Time was modeled continuously using the midpoint of each 2-minute analysis window and centred at 7 minutes. Alternative random-effects structures were compared, including participant-specific random intercepts and slopes, as well as models incorporating exposure-specific random intercepts and slopes. Models were compared using maximum likelihood estimation and AIC and BIC. The model incorporating participant-specific random intercepts and exposure-specific correlated random intercepts and time slopes provided the best fit and was retained for subsequent analyses. Fixed-effect estimates were obtained using restricted maximum likelihood estimation, and the Condition × Time interaction was additionally evaluated using a likelihood-ratio test with maximum likelihood estimation. To assess potential nonlinear changes in AP-CoP RMS, models incorporating quadratic time and Condition × Time² terms were compared with the corresponding linear models using likelihood-ratio tests. The linear and quadratic condition interactions were also evaluated jointly to assess whether temporal changes differed between conditions. A sensitivity analysis was performed with time treated as a categorical variable, with follow-up contrasts between conditions at individual time points corrected for multiple comparisons using the Holm procedure. All available observations were retained, including partial data from participants who terminated VR exposure early.

To examine the association between postural sway and cybersickness, an exposure-level linear mixed-effects model was fitted with mean FMS-N as the dependent variable and mean trial AP-CoP RMS, condition, and session as fixed effects, with participant included as a random intercept to account for repeated exposures. Mean trial RMS was calculated by averaging RMS across available 2-minute windows within each participant-condition exposure.

A complementary longitudinal linear mixed-effects analysis was used to distinguish associations related to differences in overall postural sway between exposures from those related to fluctuations within an exposure. AP-CoP RMS was decomposed into mean trial RMS and within-trial RMS deviations, calculated by subtracting each exposure’s mean RMS from its corresponding window-level values. FMS-N was included as the dependent variable, with mean trial RMS, within-trial RMS deviations, condition, session, and time included as fixed effects. The original longitudinal model incorporated participant-specific random intercepts and time slopes. An alternative model additionally incorporated exposure-specific random intercepts to account for clustering of repeated observations within individual VR exposures. Associations were examined across both specifications to assess their sensitivity to the treatment of within-exposure dependence.

To assess whether nonlinear symptom progression influenced the associations between sensorimotor measures and cybersickness, quadratic time terms were added separately to the original longitudinal coherence–FMS-N and AP-CoP RMS–FMS-N models. Linear and quadratic models were compared using maximum likelihood estimation and likelihood-ratio tests, with the random-effects structures held constant. These analyses assessed whether allowing nonlinear changes in FMS-N over time improved model fit or altered the estimated associations between sensorimotor measures and cybersickness.

## Results

### Aim 1: Virtual-motion exposure and control behaviour

#### 1A. Effects of active control on virtual-motion exposure

Mean observer speed did not differ significantly between active (M = 23.19 m/s, SD = 0.36 m/s) and passive (M = 23.31 m/s, SD = 0.02 m/s) VR, *t*(21) = −1.52, *p* = .144, mean difference = −0.12 m/s (95% CI [−0.28, 0.04] m/s, Cohen’s *d*z = −0.32; Fig. 2A). In contrast, mean absolute observer acceleration was 28.9% greater during active (M = 23.97 m/s², SD = 5.09 m/s²) than passive (M = 18.60 m/s², SD = 0.01 m/s²) VR, *t*(21) = 4.94, *p* < .001, mean difference = 5.37 m/s² (95% CI [3.11, 7.63] m/s², Cohen’s *d*z = 1.05; Fig. 2B). Thus, active control altered the dynamics of virtual self-motion, producing greater fluctuations in observer speed without a statistically detectable difference in mean travel speed.

**Figure 1:**
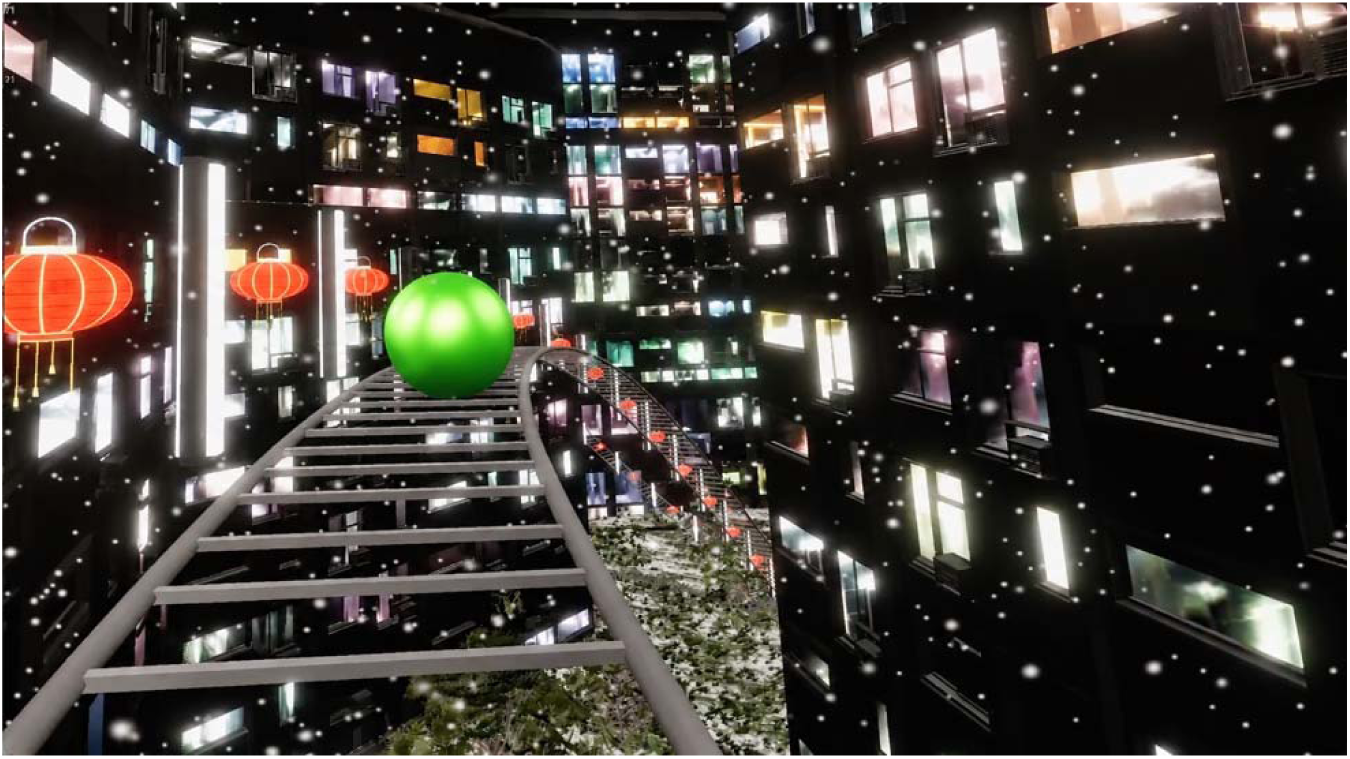
Participant view of the active rollercoaster environment. Participants travelled along a track through an urban environment featuring illuminated buildings, lanterns, and falling snow. The green sphere served as the “follow-me” object ahead of the participant along the track.

**Figure 2.**
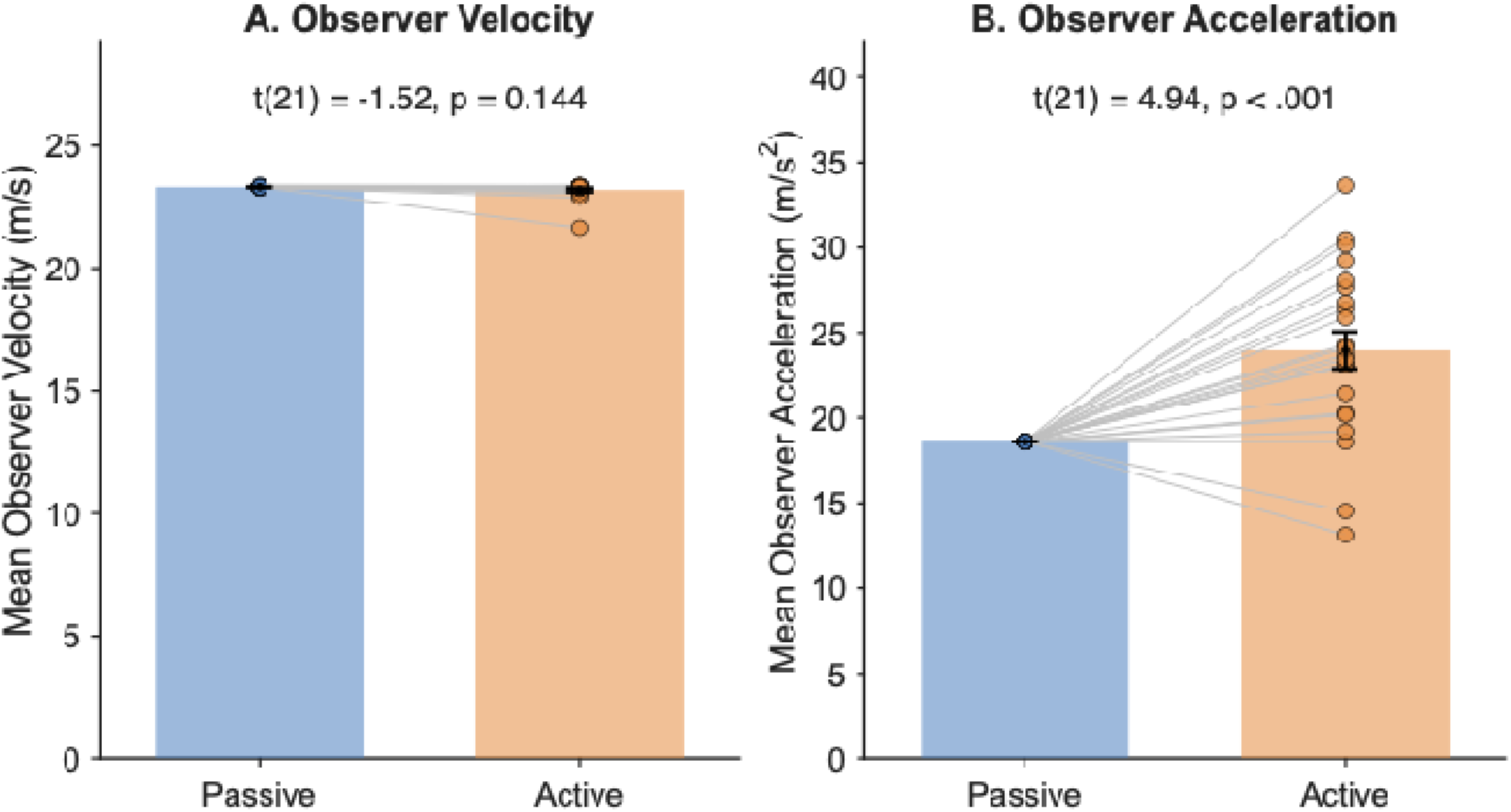
Virtual-motion characteristics during active and passive virtual reality exposure. (A) Mean observer velocity and (B) mean absolute observer acceleration during passive and active VR. Bars represent condition means (blue, passive; orange, active), with error bars indicating ±1 SE. Individual points represent participants, and connecting lines indicate paired observations across conditions. Statistical annotations indicate the t-statistics and corresponding p-values from paired-samples t-tests.

#### 1B. Association between control behaviour and cybersickness

Within the active condition, greater mean signed relative position was positively associated with peak FMS-N (Spearman’s ρ = 0.45, *p* = .033; Fig. 3A), suggesting that participants who tended to remain farther behind the follow-me object reported greater nausea severity. Given the skewed distribution of mean relative position and the presence of an extreme observation (17.1 percentage points), a sensitivity analysis was conducted excluding this observation (Fig. 3B). The positive association remained similar in magnitude but was no longer statistically significant (ρ = 0.41, *p* = .067). Thus, although the direction and magnitude of the association were relatively consistent, its statistical significance was sensitive to the inclusion of the extreme observation.

**Figure 3.**
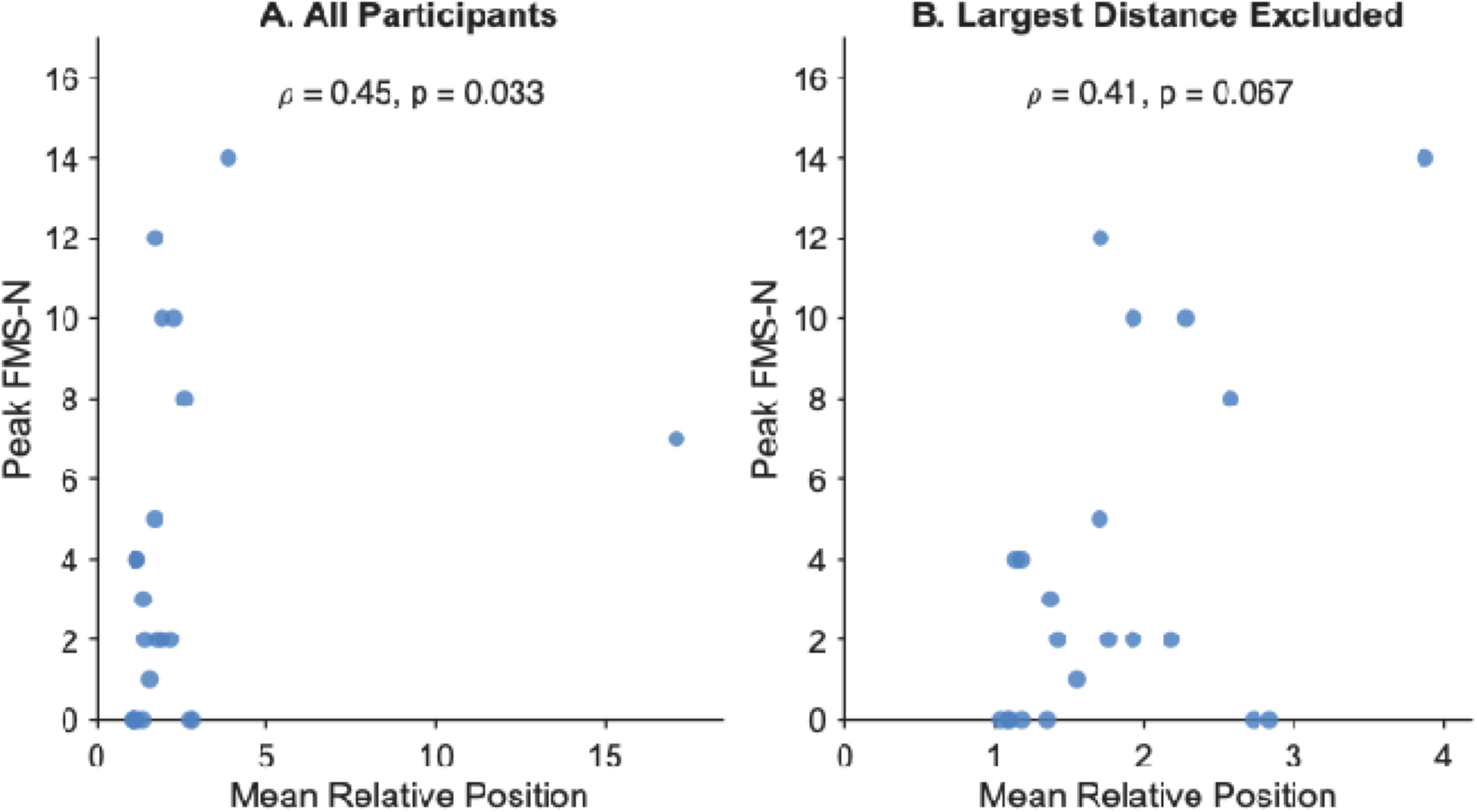
Association between mean signed relative position and nausea severity during active virtual reality exposure. (A) Relationship between mean signed relative position and peak FMS-N during active VR, including all 22 participants. (B) Sensitivity analysis excluding the participant with the greatest mean signed relative position (17.1 percentage points). Relative position is expressed in percentage points of total track completion, with positive values indicating that the participant was behind the follow-me object and negative values indicating that the participant was ahead. Each point represents an individual participant. Spearman’s rank correlation coefficients (ρ) and corresponding *p*-values are displayed in each panel.

### Aim 2: Effects of controllability on cybersickness and presence

#### 2A. Effects of active control on peak cybersickness

Peak FMS-N did not significantly differ between passive (M = 3.91, SD = 4.36) and active (M = 3.77, SD = 4.06) VR, *F* (1, 41) = 0.04, *p* = .836 (Fig. 4A). After accounting for session order, the estimated active–passive difference was −0.14 FMS units (95% CI [−1.46, 1.19]). There was no significant effect of session on peak FMS-N, *F* (1, 41) < 0.01, *p* = .945. The model had a marginal R² of 0.0003 and a conditional R² of 0.736, indicating that most of the modelled variance accounted for was associated with participant-specific differences rather than the fixed effects.

**Figure 4.**
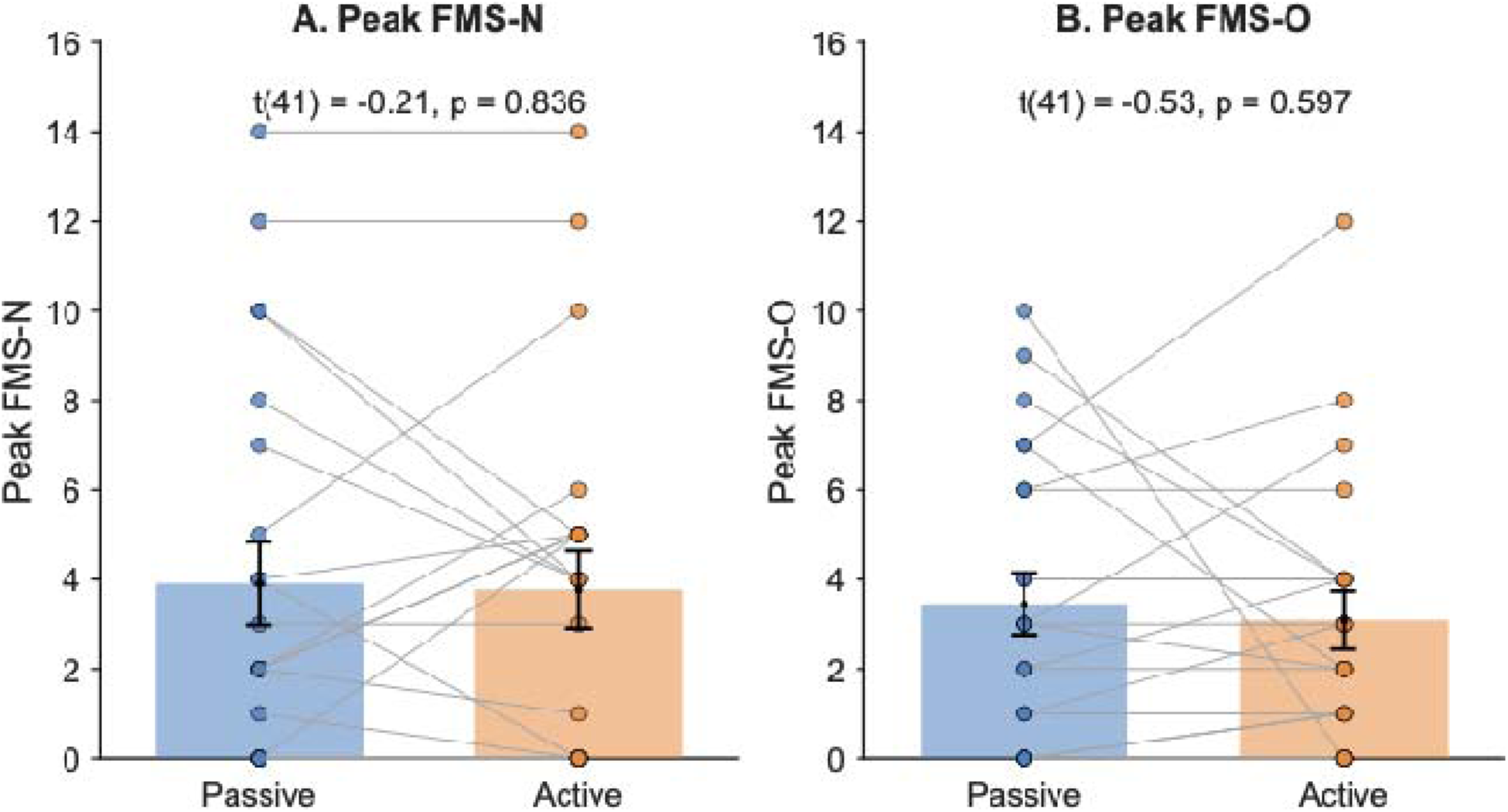
Peak cybersickness symptoms during active and passive virtual reality exposure. (A) Peak FMS-N scores and (B) peak FMS-O scores during passive and active VR. Bars represent condition means (blue, passive; orange, active), with error bars indicating ±1 SE. Individual points represent participants, and connecting lines indicate paired observations across conditions. Statistical annotations indicate the t-statistics and corresponding p-values for the condition effect from linear mixed-effects models accounting for session order and participant-specific random intercepts.

Similarly, peak FMS-O did not significantly differ between passive (M = 3.45, SD = 3.25) and active (M = 3.09, SD = 3.05) VR, *F* (1, 41) = 0.28, *p* = .597 (Fig. 4B). The estimated active–passive difference was −0.36 FMS units (95% CI [−1.74, 1.01]). There was no significant effect of session on peak FMS-O, *F* (1, 41) = 1.44, *p* = .237. Marginal and conditional R² values were 0.020 and 0.493, respectively, again indicating that participant-specific differences accounted for substantially more variability than the fixed effects.

#### 2B. Effects of active control on progression of cybersickness symptoms

Changes in nausea (FMS-N) and oculomotor symptoms (FMS-O) during active and passive VR were examined using separate linear mixed-effects models. Each analysis included 669 observations from 22 participants across 44 VR exposures. Condition, time, their interaction, and session were included as fixed effects. Models with participant-specific random intercepts and exposure-specific correlated random intercepts and slopes provided the lowest Akaike information criterion (AIC) and Bayesian information criterion (BIC) values among the four random-effects structures evaluated for both outcomes.

The linear mixed-effects model for FMS-N revealed no significant Condition × Time interaction (β = 0.091, SE = 0.305, 95% CI [−0.507, 0.689], *p* = 0.766), indicating no statistically detectable difference in the rate of nausea progression between active and passive VR (Fig. 5A). Neither the main effect of condition (β = 1.087, *p* = 0.618) nor session (β = −0.063, *p* = 0.790) was significant. The time coefficient was also not statistically significant (β = 0.355, *p* = 0.100). The model had a marginal R² of 0.048 and a conditional R² of 0.992, indicating that the fixed effects accounted for relatively little of the modelled variance compared with the combined fixed and random effects.

**Figure 5.**
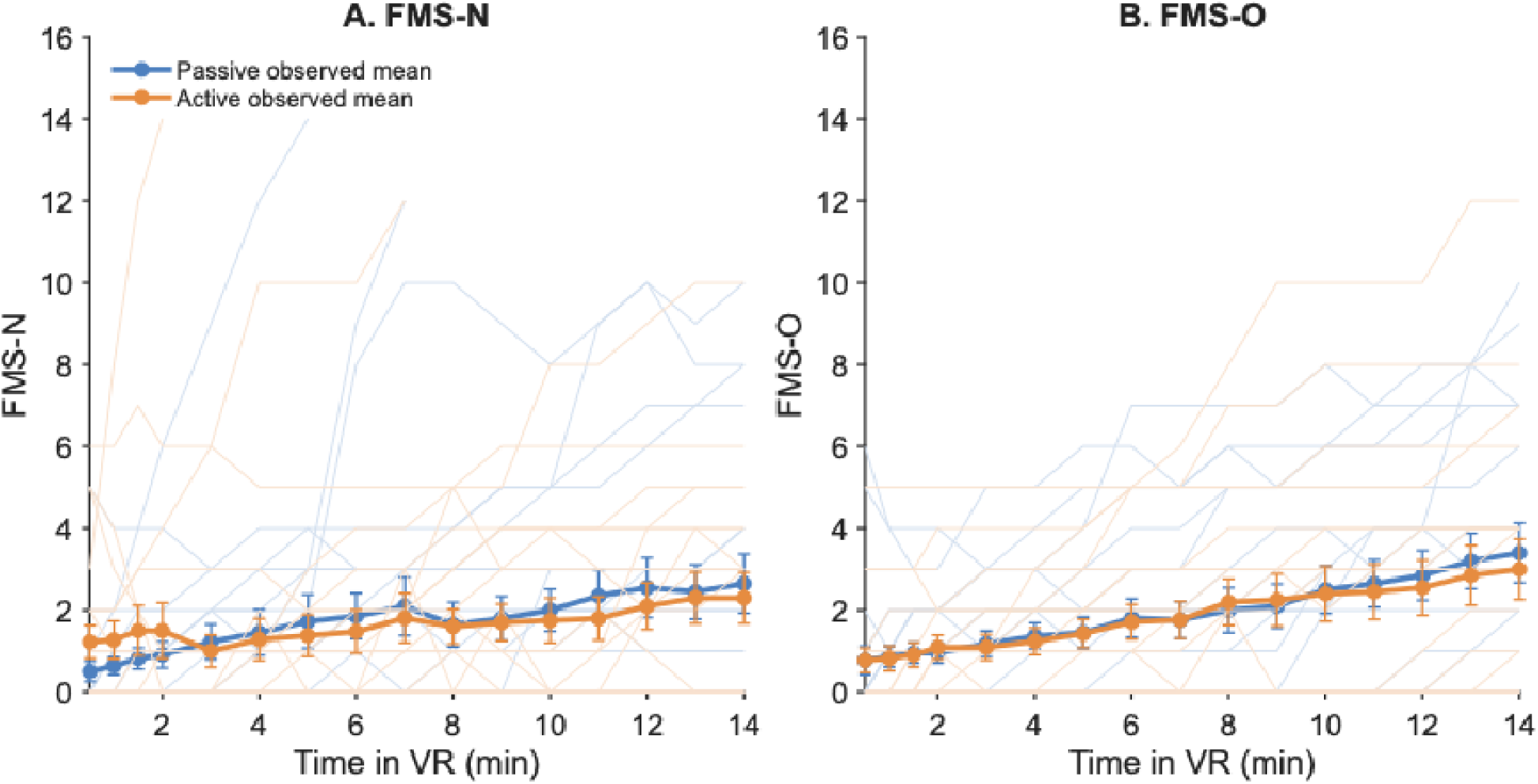
Progression of cybersickness symptoms during active and passive virtual reality exposure. (A) FMS-N and (B) FMS-O scores throughout VR exposure. Thick lines and markers represent observed condition means (blue, passive; orange, active), with error bars indicating ±1 SE. Thin, lightly coloured lines represent individual exposure trajectories.

Adding quadratic time terms improved model fit according to a likelihood-ratio test (χ² (2) = 9.24, *p* = 0.0099), although AIC favoured the quadratic model whereas BIC favoured the simpler linear model. This provided some evidence that nausea progression may not have followed a strictly linear trajectory. However, the joint interaction between condition and the linear and quadratic time terms was not significant (χ² (2) = 4.14, *p* = 0.126), providing no statistically significant evidence that the temporal pattern of nausea differed between active and passive VR.

Four of the 44 VR exposures were terminated before the final measurement, involving two participants who reported elevated nausea severity. Sensitivity analyses were therefore performed using an alternative random-effects covariance structure and after excluding these two participants. The Condition × Time interaction remained nonsignificant when the random intercept–slope covariance was removed (β = −0.077, *p* = 0.689) and when participants who terminated early were excluded (β = −0.050, 95% CI [−0.182, 0.082], *p* = 0.459). These findings indicate that the absence of a statistically detectable condition-dependent difference was consistent across these sensitivity analyses, although the estimated coefficients varied. The primary FMS N model also exhibited a near-singular exposure-level random-effects covariance matrix (intercept–slope correlation = 0.995), warranting caution when interpreting the estimated coefficients and conditional R².

In contrast to nausea, oculomotor symptom severity increased significantly with time during passive VR (β = 0.187, SE = 0.050, 95% CI [0.089, 0.284], *p* < 0.001). However, there was no significant Condition × Time interaction (β = −0.011, SE = 0.071, 95% CI [−0.150, 0.127], *p* = 0.873), indicating no statistically detectable difference in the rate of oculomotor symptom progression between active and passive VR (Fig. 5B). Neither condition (β = 0.002, *p* = 0.997) nor session (β = −0.375, *p* = 0.194) had a significant main effect. The marginal and conditional R² values were 0.124 and 0.940, respectively, indicating that participant- and exposure-specific random effects accounted for a substantial proportion of the modelled variance beyond the fixed effects.

Adding quadratic time terms improved model fit according to a likelihood-ratio test (χ² (2) = 6.70, *p* = 0.035), although AIC and BIC again favoured different models. However, the joint Condition × Time and Condition × Time² interaction was not statistically significant (χ² (2) = 5.72, *p* = 0.057), indicating that a condition-dependent difference in the nonlinear temporal pattern was not established. Overall, neither nausea nor oculomotor symptom progression showed a statistically significant difference between active and passive VR, although the temporal patterns of both symptom categories showed evidence of potential nonlinearity.

#### 2C. Effects of active control on SSQ scores

Total SSQ change scores did not significantly differ between passive (M = 29.92, SD = 31.12) and active (M = 26.35, SD = 35.28) VR, *F* (1, 41) = 0.22, *p* = 0.641 (Fig. 6A). After accounting for session order, the estimated difference between active and passive conditions was −3.57 points (SE = 7.60, 95% CI [−18.93, 11.79]). There was also no significant effect of session on total SSQ change (β = −5.27, 95% CI [−20.63, 10.09], *p* = 0.492). The model had a marginal R² of 0.009 and a conditional R² of 0.434, indicating that the fixed effects accounted for relatively little of the modelled variance compared with the combined fixed and random effects.

**Figure 6.**
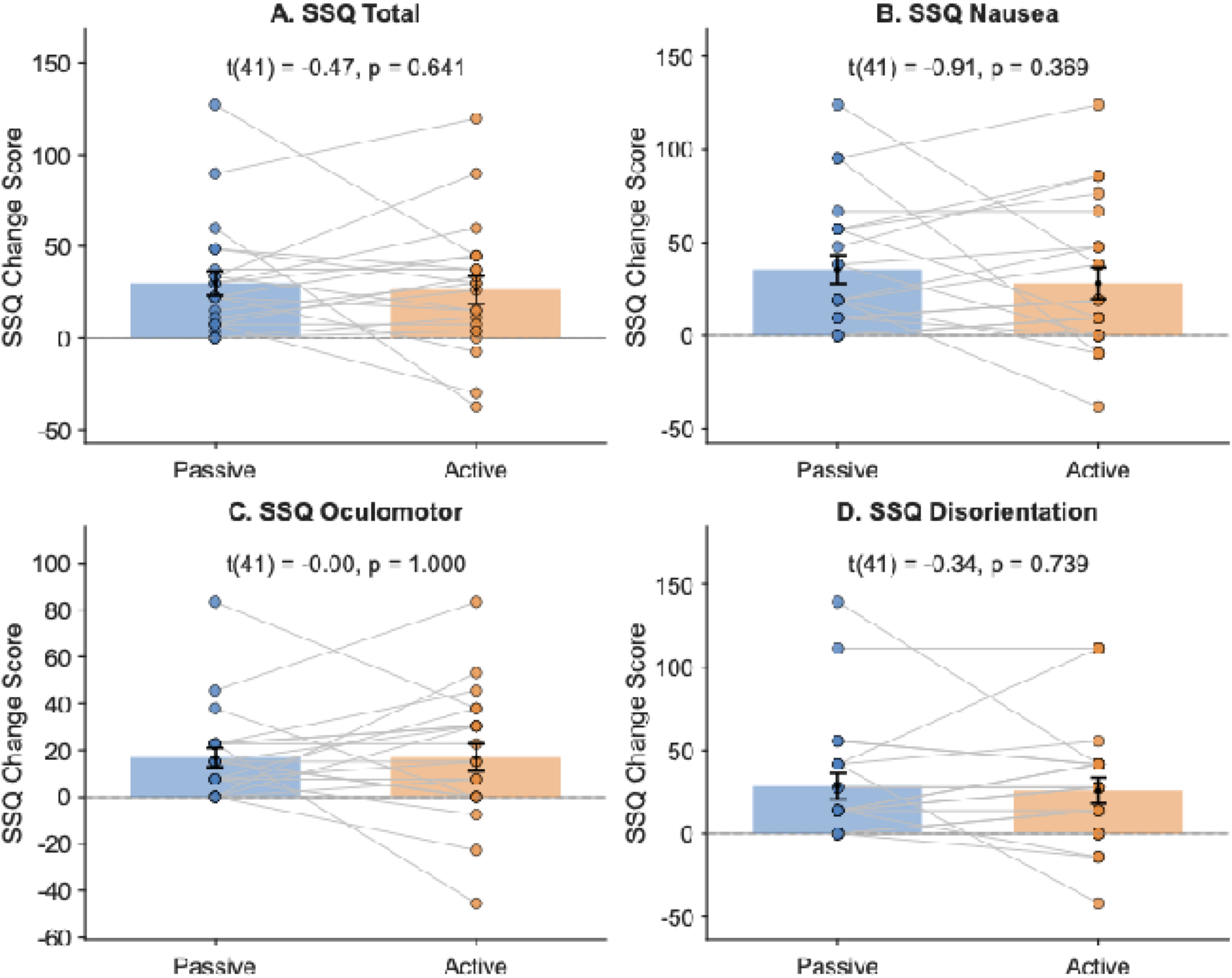
Effects of active control on Simulator Sickness Questionnaire (SSQ) symptom change scores during virtual reality exposure. Pre- to post-exposure changes in (A) SSQ Total, (B) Nausea, (C) Oculomotor, and (D) Disorientation scores during passive and active VR. Bars represent condition means (blue, passive; orange, active), with error bars indicating ±1 SE. Individual points represent participants, and connecting lines indicate paired observations across conditions. The dashed horizontal line indicates no change from pre- to post-exposure. Statistical annotations report the t-statistics and corresponding p-values for the condition effects from linear mixed-effects models accounting for session order and participant-specific random intercepts.

Similarly, there were no significant effects of condition on Nausea (β = −7.37, 95% CI [−23.77, 9.03], *p* = 0.369), Oculomotor (β = 0.00, 95% CI [−12.09, 12.09], *p* = 1.000), or Disorientation (β = −2.53, 95% CI [−17.76, 12.70], *p* = 0.739) subscale change scores (Fig. 6B,C,D). Session effects were also not significant for Nausea (*p* = 0.369), Oculomotor (*p* = 0.362), or Disorientation (*p* = 0.868). Marginal R² values were 0.019, 0.013, and 0.002 for Nausea, Oculomotor, and Disorientation, respectively, whereas conditional R² values were 0.503, 0.315, and 0.534. Overall, active control did not produce statistically detectable differences in total SSQ change or any of the three symptom subscales compared with passive VR.

#### 2D. Effects of active control on presence

IPQ presence scores did not significantly differ between passive (M = −0.77, SD = 14.54) and active (M = 0.77, SD = 14.76) VR, *F* (1, 41) = 0.69, *p* = 0.412 (Fig. 7). After accounting for session order, the estimated difference between active and passive conditions was 1.55 points (SE = 1.87, 95% CI [−2.22, 5.31]). However, there was a significant effect of session, *F* (1, 41) = 6.17, *p* = 0.017, with IPQ scores estimated to be 4.64 points lower during the second session than during the first (95% CI [−8.41, −0.87]). The model had a marginal R² of 0.028 and a conditional R² of 0.823, indicating that participant-specific random effects accounted for a substantial proportion of the modelled variance beyond the fixed effects.

**Figure 7.**
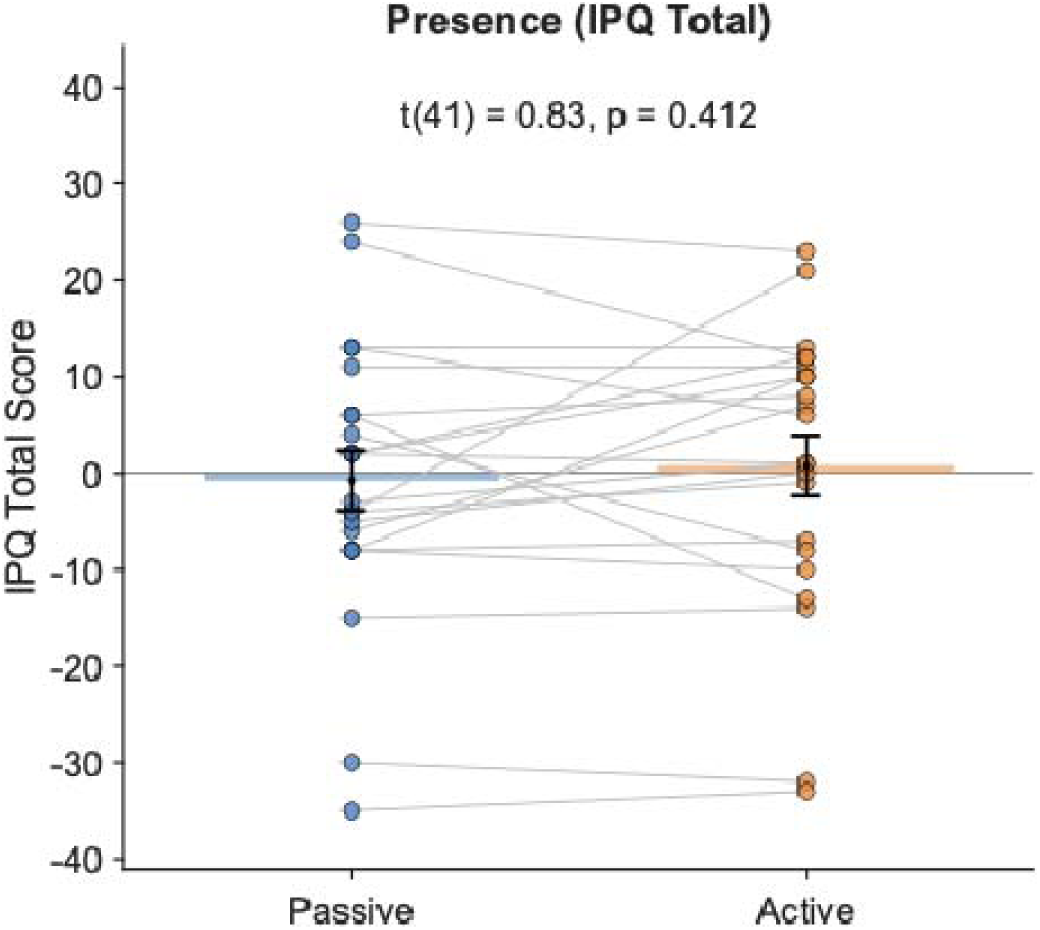
Effects of active control on presence during virtual reality exposure. Total IPQ scores during passive and active VR. Bars represent condition means (blue, passive; orange, active), with error bars indicating ±1 SE. Individual points represent participants, and connecting lines indicate paired observations across conditions. The statistical annotation reports the t-statistic and corresponding p-value for the condition effect from a linear mixed-effects model accounting for session order and participant-specific random intercepts.

### Aim 3: Visuomotor coupling and cybersickness

#### 3A. Effects of active control on visuomotor coherence over time

Changes in visuomotor coherence over time were examined using linear mixed-effects models, with condition, time, their interaction, and session included as fixed effects. The analysis included 289 observations from 22 participants across 44 VR exposures. Among the random-effects structures evaluated, a model incorporating participant- and exposure-specific random intercepts provided the best fit based on AIC and BIC.

The Condition × Time interaction was not significant (β = 0.000860, SE = 0.001036, 95% CI [−0.001180, 0.002899], *p* = 0.407), indicating no statistically detectable difference in the rate of change in visuomotor coherence between active and passive VR (Fig. 8). Coherence decreased significantly over time during passive VR (β = −0.00206 coherence/min, *p* = 0.005), whereas the estimated decrease during active VR was not statistically significant (β = −0.00120 coherence/min, *p* = 0.104). Neither the main effect of condition (β = −0.01181, *p* = 0.141) nor session (β = −0.01461, *p* = 0.069) was significant.

**Figure 8.**
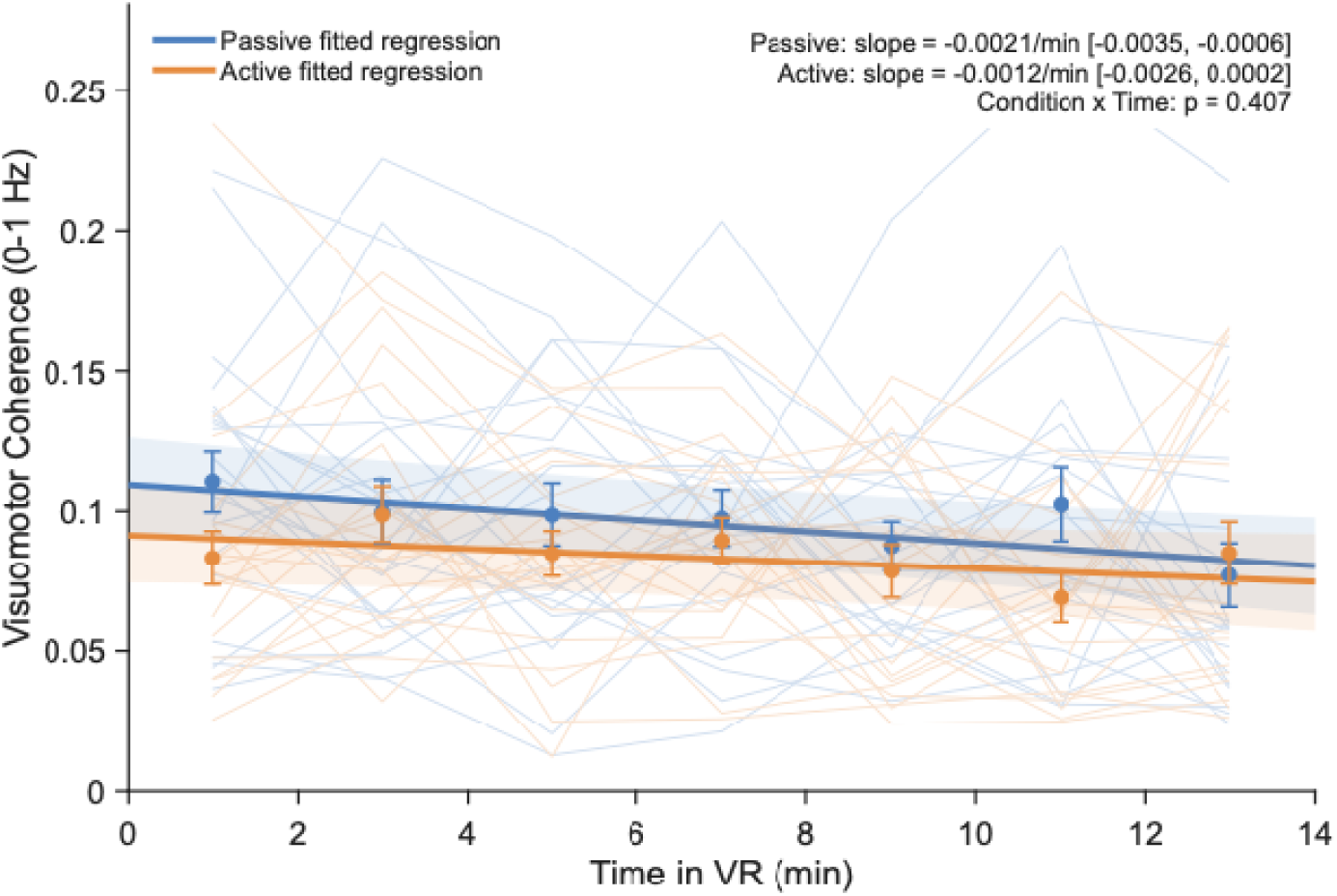
Visuomotor coherence across active and passive virtual reality exposure. Visuomotor coherence between simulated self-motion (Observer Y) and AP-CoP across seven consecutive 2-minute analysis windows during passive (blue) and active (orange) VR. Thick solid lines represent fitted population-level trajectories from the primary linear mixed-effects model, averaged equally across sessions, with shaded regions indicating pointwise 95% confidence intervals. Filled circles represent observed condition means, with error bars indicating ±1 SE. Thin, lightly coloured lines represent individual exposure trajectories. Condition-specific regression slopes (β, coherence units/min) and their 95% confidence intervals are displayed within the figure, along with the Condition × Time interaction *p*-value. Coherence was averaged across frequencies from 0.25 to 1.00 Hz.

Including quadratic time effects did not improve model fit (χ² (2) = 0.004, *p* = 0.998), and the joint interaction between condition and the linear and quadratic time terms was not significant (χ² (2) = 0.694, *p* = 0.707). Similarly, treating time as a categorical variable revealed no significant Condition × Time interaction (*F* (6, 274) = 1.70, *p* = 0.121). Post hoc active–passive comparisons at individual time points were not significant following Holm correction (all adjusted *p* ≥ 0.085). Together, these findings indicate that visuomotor coherence tended to decrease across VR exposure, without evidence that active control significantly altered its temporal progression.

#### 3B. Full trial visuomotor coherence and gain

Analysis of the concatenated full-trial spectra revealed frequency-specific differences in pooled visuomotor coupling between active and passive VR (Fig. 9A). Significant coherence was observed from 0.25 to 0.50 Hz during active VR and from 0.25 to 1.00 Hz during passive VR. Difference-of-coherence analysis revealed significantly greater pooled visuomotor coherence during passive than active VR from 0.25 to 0.75 Hz, where differences exceeded the spectral confidence limits (Fig. 9B). This frequency range corresponded to the region in which visuomotor coherence was greatest.

**Figure 9.**
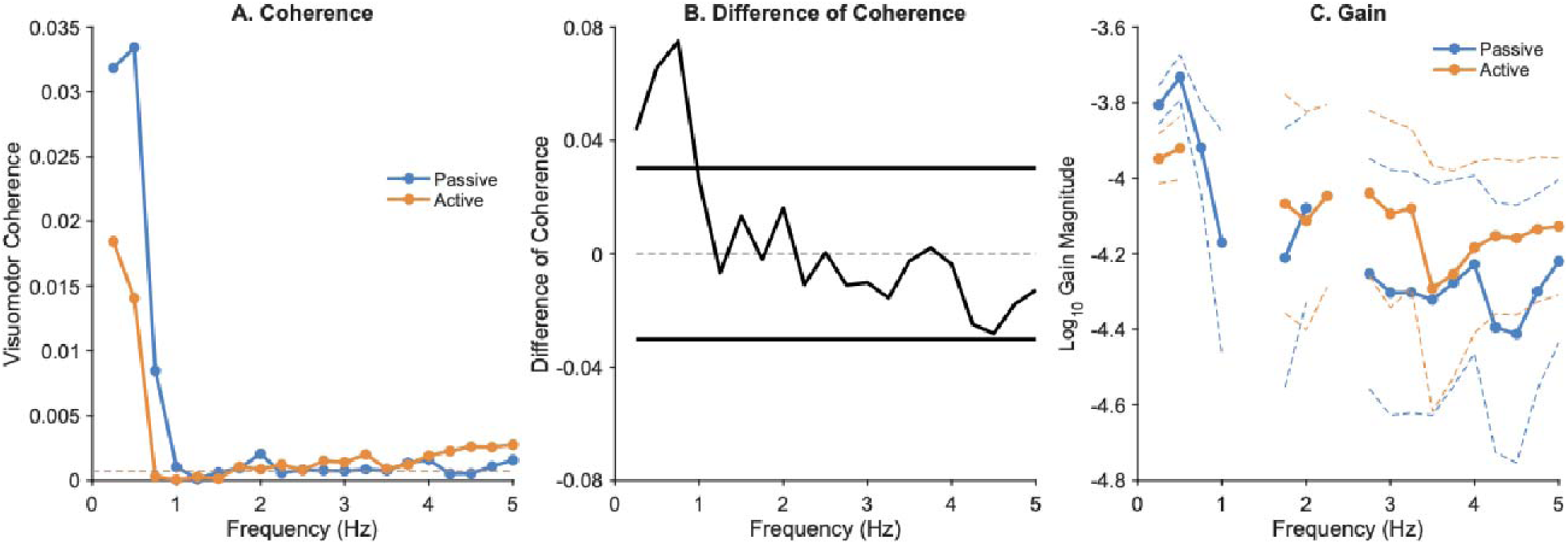
Visuomotor coupling during active and passive VR. **(A)** Coherence spectra between virtual observer motion along the Y-axis and AP-CoP displacement during passive (blue) and active (orange) VR, calculated from concatenated signals that were mean-centred and RMS-normalized separately for each participant. Dashed lines indicate the condition-specific 95% coherence significance thresholds. **(B)** Difference-of-coherence analysis comparing pooled visuomotor coupling between passive and active conditions. Solid horizontal lines indicate the 95% confidence limits, and the dashed horizontal line indicates zero difference. **(C)** Log gain magnitude spectra for passive (blue) and active (orange) VR, calculated from raw, non-RMS-normalized signals. Dashed lines indicate pointwise 95% confidence limits, with gain estimates displayed only at frequencies where coherence exceeded the corresponding significance threshold. Spectral estimates were calculated from signals concatenated across participants and do not represent participant-level averages.

Pooled gain was higher during passive than active VR at 0.25 and 0.50 Hz, where the pointwise 95% confidence limits did not overlap (Fig. 9C). After back-transforming the logarithmic gain estimates to linear gain, active gain was 27.94% and 35.16% lower than passive gain at 0.25 and 0.50 Hz, respectively, corresponding to an average reduction of 31.55% across these frequencies.

The concatenated spectral analyses suggested greater pooled low frequency visuomotor coupling and gain during passive compared with active VR. However, because these analyses were performed on signals concatenated across participants, they did not explicitly account for individual differences in visuomotor coupling or the repeated-measures structure of the study. In contrast, the longitudinal mixed-effects analysis accounted for participant-level variability and did not identify a statistically significant overall condition effect or Condition × Time interaction in coherence averaged across 0.25–1 Hz.

#### 3C. Association between visuomotor coherence and cybersickness

An exposure-level linear mixed-effects model examined whether mean visuomotor coherence was associated with mean nausea severity during VR exposure (Fig. 10). Greater mean coherence was significantly associated with lower mean FMS-N (β = −21.54, SE = 10.05, 95% CI [−41.85, −1.22], *p* = 0.038). A 0.01-unit increase in mean coherence corresponded to approximately 0.22 units lower mean FMS-N. Neither condition (*p* = 0.832) nor session (*p* = 0.710) was significantly associated with mean FMS-N.

**Figure 10.**
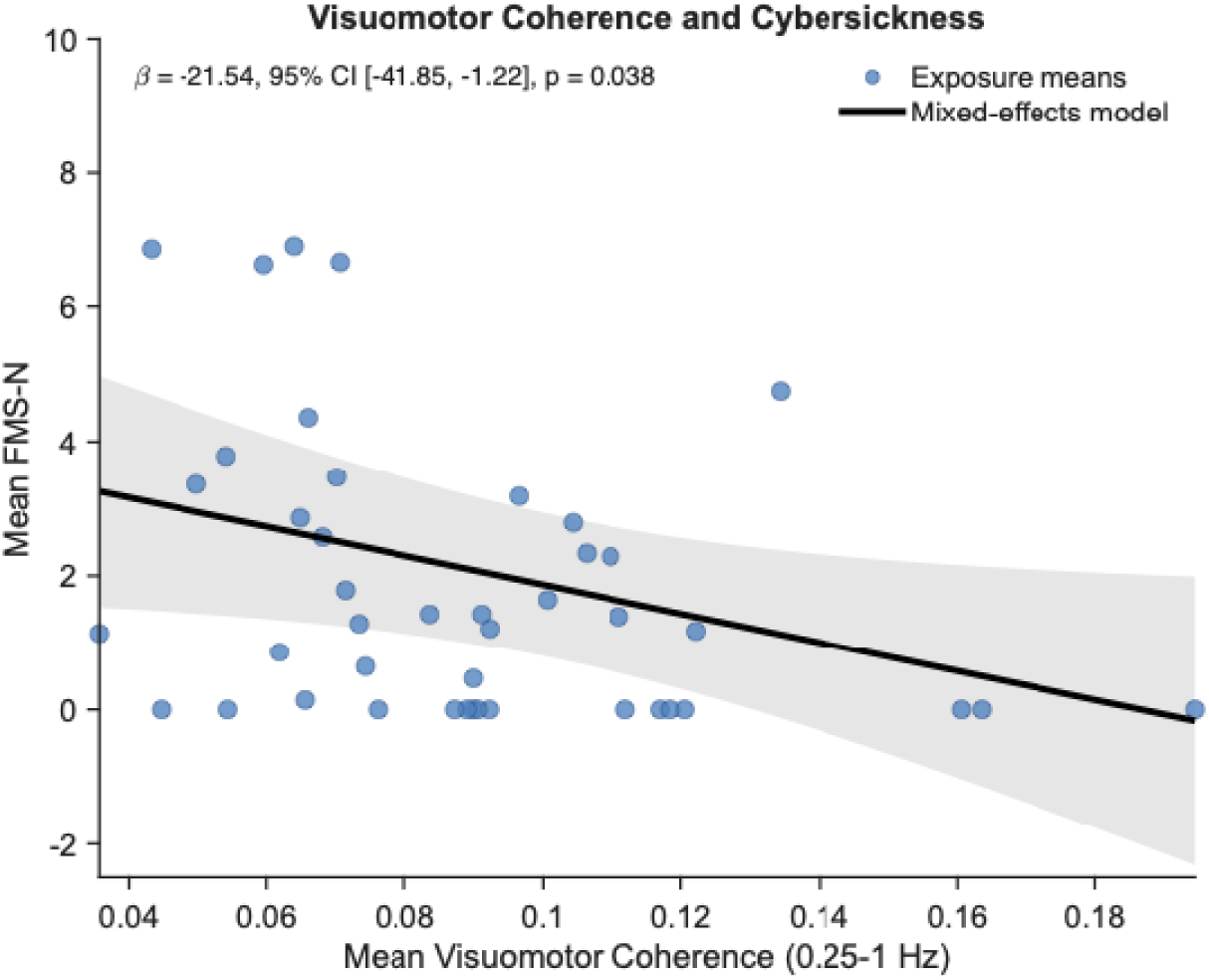
Association between visuomotor coherence and cybersickness during virtual reality exposure. Each point represents the mean visuomotor coherence (0.25–1 Hz) and mean nausea FMS-N score for an individual participant-condition exposure (n = 44 exposures from 22 participants). The solid line represents the fixed-effect prediction from an exposure-level linear mixed-effects model, with the shaded region indicating the 95% confidence interval. The model included condition and session as fixed effects and participant as a random intercept.

Complementary longitudinal analyses indicated that the association between exposure-level coherence and FMS-N was sensitive to the random-effects structure. Although the original longitudinal model identified a significant negative association (β = −12.40, 95% CI [−20.40, −4.41], *p* = 0.002), this association was not statistically significant after including exposure-specific random intercepts (β = −6.04, 95% CI [−21.47, 9.40], *p* = 0.442). The inclusion of exposure-specific random intercepts substantially improved model fit (AIC = 965.3 versus 1091.1). Within-exposure deviations in coherence were not significantly associated with concurrent FMS-N in either model (both *p* > 0.80).

In a sensitivity analysis of the original longitudinal model restricted to complete exposures, the association between mean trial coherence and FMS-N remained significant (β = −11.15, 95% CI [−18.38, −3.91], *p* = 0.003), indicating that the association observed in this model was not solely attributable to incomplete exposures. Overall, the exposure-level analysis supported an inverse association between mean visuomotor coherence and nausea severity. However, the longitudinal evidence was sensitive to the random-effects structure, and within-exposure fluctuations in coherence were not significantly associated with concurrent nausea symptoms.

### Aim 4: Postural behaviour and cybersickness

#### 4A. Effects of active control on postural sway over time

Changes in AP-CoP RMS over time were examined using linear mixed-effects models, with condition, time, their interaction, and session included as fixed effects. The analysis included 289 observations from 22 participants across 44 VR exposures. Among the random-effects structures evaluated, a model incorporating participant-specific random intercepts and exposure-specific correlated random intercepts and time slopes provided the best fit based on AIC and BIC. Regression coefficients and corresponding confidence intervals are expressed in millimetres for ease of interpretation.

The Condition × Time interaction was not significant (β = −0.0271 mm/min, 95% CI [−0.249, 0.195], *p* = 0.810), indicating no statistically detectable difference in the rate of change in AP-CoP RMS between active and passive VR (Fig. 11). AP-CoP RMS did not change significantly over time in either the passive (β = −0.0741 mm/min, *p* = 0.358) or active condition (β = −0.101 mm/min, *p* = 0.209). Neither the estimated condition difference at the centred time point of 7 min (β = −0.0434 mm, *p* = 0.931) nor the main effect of session (β = −0.380 mm, *p* = 0.446) was significant.

**Figure 11.**
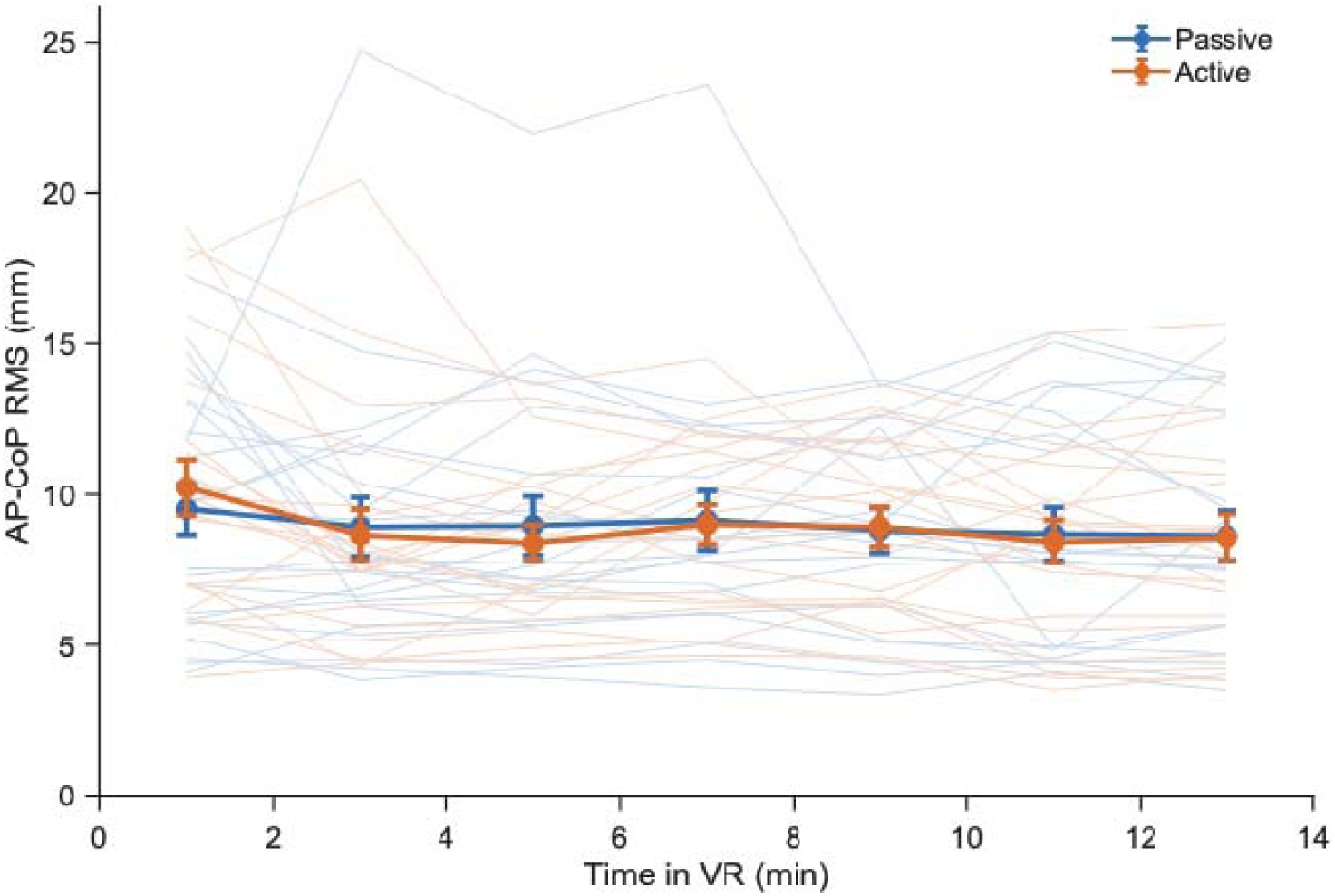
Anterior–posterior postural sway during active and passive VR. Mean AP-CoP RMS displacement across seven consecutive 2-minute windows during passive (blue) and active (orange) VR exposure. Thick lines and markers represent condition-specific observed means, with error bars indicating standard errors. Thin, lighter lines represent individual participant trajectories within each condition. Time points correspond to the midpoints of the 2-minute analysis windows. The number of observations decreased over time because some participants terminated VR exposure early.

Including quadratic time effects did not significantly improve model fit (χ² (2) = 3.30, *p* = 0.192), and the joint interaction between condition and the linear and quadratic time terms was not significant (χ² (2) = 1.57, *p* = 0.457). Similarly, treating time as a categorical variable revealed no significant Condition × Time interaction (*F* (6, 274) = 0.63, *p* = 0.706). No active–passive comparisons at individual time points were significant following Holm correction (all adjusted *p* = 1.000).

A sensitivity analysis restricted to the 40 complete VR exposures (280 observations) yielded consistent results, with no significant Condition × Time interaction (β = −0.0427 mm/min, 95% CI [−0.267, 0.182], *p* = 0.708). Together, these findings provided no statistically significant evidence of systematic changes in AP-CoP RMS throughout VR exposure or of an effect of active control on postural sway magnitude or its temporal progression.

#### 4B. Association between postural sway and cybersickness

An exposure-level linear mixed-effects model examined whether mean postural sway was associated with mean nausea severity during VR exposure. Regression coefficients describing associations between AP-CoP RMS and FMS-N are expressed in FMS-N units per millimetre throughout this section. Greater mean AP-CoP RMS was significantly associated with higher mean FMS-N (β = 0.378 FMS-N units/mm, 95% CI [0.147, 0.608], *p* = 0.002; Fig. 12). A 1-mm increase in mean AP-CoP RMS corresponded to approximately 0.38 units higher mean FMS-N. Neither condition (*p* = 0.648) nor session (*p* = 0.480) was significantly associated with mean FMS-N. A sensitivity analysis restricted to the 40 complete VR exposures (20 participants) revealed a similar positive association (β = 0.366, 95% CI [0.205, 0.528], *p* < 0.001), indicating that the exposure-level association was robust to the exclusion of incomplete exposures.

**Figure 12.**
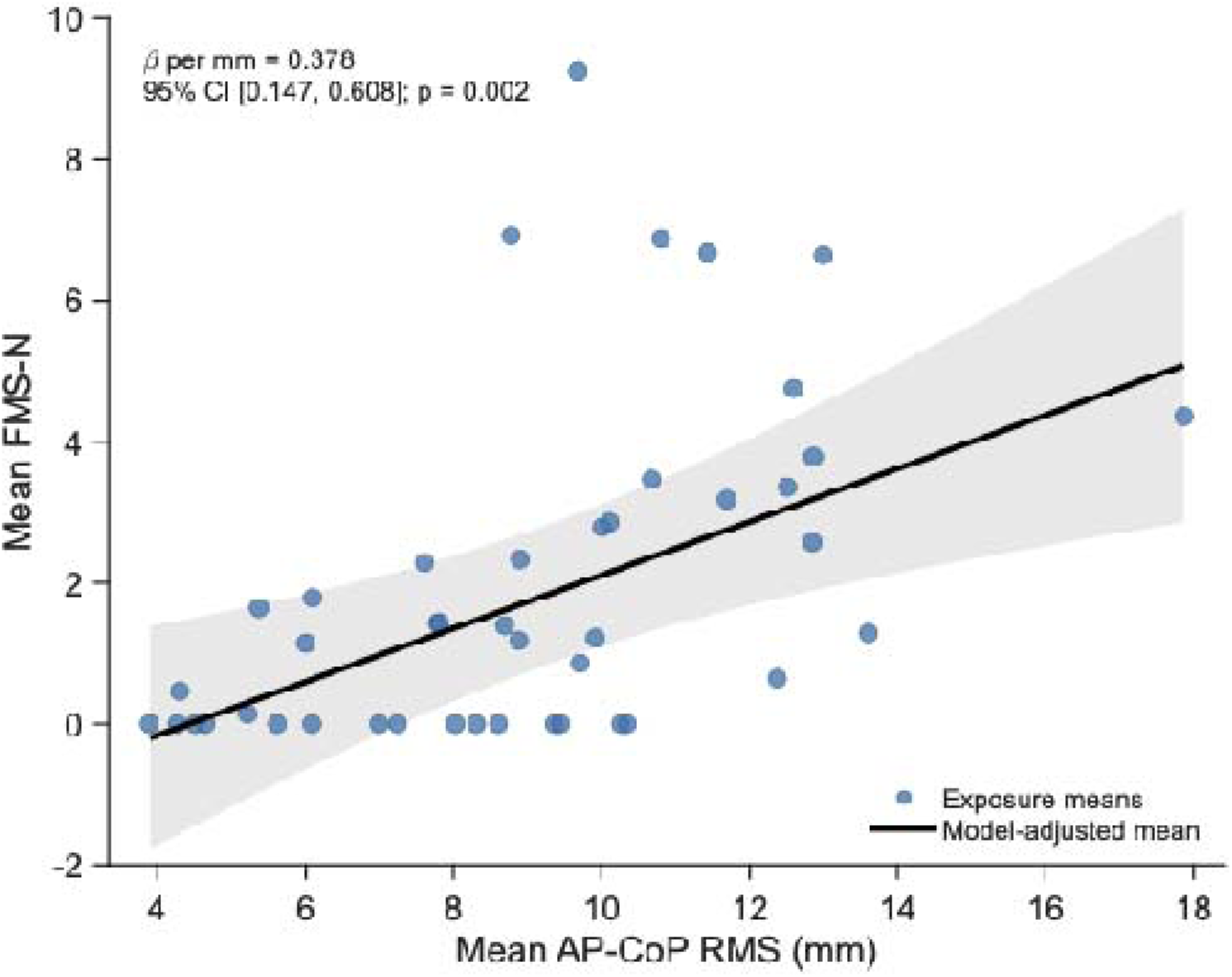
Association between postural sway and cybersickness during VR exposure. Each point represents the mean AP-CoP RMS displacement and mean nausea FMS-N score for an individual participant-condition exposure (44 exposures from 22 participants). The solid black line represents the fixed-effect prediction from an exposure-level linear mixed-effects model, with the grey shaded region indicating the 95% confidence interval around the fitted relationship. The model included AP-CoP RMS, condition, and session as fixed effects, with participant included as a random intercept.

Complementary longitudinal analyses examined whether exposure-level differences and within-exposure fluctuations in AP-CoP RMS were associated with FMS-N. The association between mean AP-CoP RMS and FMS-N was sensitive to the random-effects structure. The original longitudinal model identified a significant positive association (β = 0.254, *p* < 0.001), whereas this association was not statistically significant after including exposure-specific random intercepts (β = 0.131, *p* = 0.115). Conversely, within-exposure deviations in AP-CoP RMS were positively associated with concurrent FMS-N in the exposure-adjusted longitudinal model (β = 0.088, 95% CI [0.030, 0.146], *p* = 0.003), although this association was not significant in the original model (*p* = 0.165).

Including a quadratic time term did not improve the fit of the original longitudinal model (χ² (1) = 0.006, *p* = 0.937). The positive association between mean AP-CoP RMS and FMS-N remained significant in the quadratic model (β = 0.254, *p* < 0.001), whereas the association with within-exposure deviations remained nonsignificant (*p* > 0.16). Together, these findings support a positive association between mean postural sway and mean nausea severity across VR exposures that was robust to the exclusion of incomplete exposures. However, longitudinal evidence for associations involving both exposure-level differences and within-exposure fluctuations in postural sway was sensitive to the random-effects structure.

## Discussion

The present study investigated whether active control of virtual self-motion influences cybersickness, visuomotor coupling, and postural behaviour during immersive VR. Contrary to our initial hypothesis, greater mean visuomotor coherence across an exposure was associated with lower mean nausea severity, whereas greater mean postural sway was associated with higher nausea severity. Although these associations were significant in exposure-level analyses, the corresponding longitudinal associations were sensitive to random-effects specification. Active control increased mean absolute acceleration but did not produce statistically detectable differences in cybersickness severity, symptom progression, or presence. Although pooled spectral analyses revealed greater visuomotor coherence and gain at selected frequencies during passive VR, longitudinal analyses identified no significant condition differences in visuomotor coherence or postural sway, or in their temporal progression. Collectively, these findings raise the possibility that successful accommodation to multisensory conflict involves maintaining consistent coupling between visual motion and postural responses while limiting overall postural sway, highlighting the importance of considering the organization of postural behaviour relative to sensory information rather than its magnitude alone.

### Visuomotor coupling and cybersickness

A central objective of the present study was to determine whether visuomotor coupling was associated with cybersickness severity and how it changed during VR exposure. We hypothesized that greater visuomotor coherence would be associated with greater cybersickness, as stronger coupling between visual motion and postural responses might reflect a greater influence of conflicting visual information. Contrary to this prediction, greater mean visuomotor coherence across an exposure was associated with lower mean nausea severity.

Previous research has suggested that the capacity to downweight visual information during postural control may be important for reducing cybersickness susceptibility (20). Weech, Calderon, et al. (20) reported that individuals who exhibited greater ratios of CoP path length between high- and low-amplitude visual oscillations before VR exposure experienced greater subsequent disorientation and oculomotor discomfort. Although this may initially appear to contrast with the present association between greater visuomotor coherence and lower nausea severity, an important distinction is the timing of the sensorimotor assessments. Whereas Weech, Calderon, et al. (20) examined the modulation of postural responses to visual motion before VR exposure as an index of sensory reweighting capacity, the present study examined visuomotor coupling during ongoing multisensory conflict. The sensorimotor characteristics that predispose individuals to cybersickness may therefore differ from those associated with successful accommodation to sensory conflict during exposure. Although a greater capacity to downweight visual information before VR may be associated with lower susceptibility, maintaining consistent postural responses relative to visual motion during VR may reflect a means of accommodating the altered sensory environment.

The direction of the observed coherence–cybersickness association is particularly interesting when considered alongside previous findings concerning vestibulomotor coupling. Goar and Barnett-Cowan (10) reported that individuals with lower baseline vestibulomotor coupling demonstrated lower cybersickness susceptibility, whereas symptomatic individuals progressively reduced vestibulomotor coupling during VR exposure. Considered together, these findings raise the possibility that lower cybersickness susceptibility may be associated with a pattern of sensorimotor behaviour characterized by lower baseline vestibulomotor coupling and greater visuomotor coherence during exposure. During immersive VR, compelling visual motion can generate a sensation of self-motion without corresponding physical movement, creating discrepancies between visual, vestibular, and somatosensory information. In an environment dominated by sustained visual motion, maintaining a consistent relationship between visual stimulation and postural responses may reflect an ability to accommodate visually specified self-motion despite these sensory discrepancies. Rather than exacerbating sensory conflict, stronger visuomotor coupling may therefore reflect a more effective organization of sensorimotor behaviour in response to the altered sensory environment. One possible mechanism underlying this pattern is sensory reweighting that favours visual information when visual and vestibular cues provide conflicting estimates of self-motion. Alternatively, greater visuomotor coherence may reflect more consistent organization of motor responses without necessarily involving changes in relative sensory weighting. Coherence does not directly quantify sensory weighting, and visuomotor and vestibulomotor coupling were examined in separate studies. Concurrent assessment of visuomotor and vestibulomotor coupling, alongside experimental approaches designed to quantify modality-specific contributions to postural control, is needed to determine whether these relationships reflect a coordinated sensory reweighting strategy associated with lower cybersickness susceptibility.

The longitudinal findings provide additional context for understanding how visuomotor coupling changes during VR exposure. Akizuki et al. (26) reported reduced visual dependence for postural control following VR exposure, suggesting that prolonged exposure to visually simulated motion may alter the use of visual information for balance. In the present study, visuomotor coherence decreased significantly over time during passive VR, although the absence of a significant Condition × Time interaction indicated that temporal trends did not differ detectably between active and passive conditions. This reduction may appear inconsistent with the inverse association between mean coherence and nausea severity, but the findings address different aspects of sensorimotor behaviour: changes in coupling during exposure versus differences in average coupling across exposures. One possibility is that sustained sensory discrepancies progressively reduce the contribution of visual information to postural control as the sensorimotor system responds to conflicting sensory inputs. However, adjustments elicited by sensory conflict do not necessarily constitute effective strategies for mitigating cybersickness. Alternatively, declining coherence may reflect habituation to visual stimulation, changes in attentional engagement, or increasing postural variability unrelated to visual motion, rather than a reduction in visual weighting. Thus, the mechanisms responsible for declining visuomotor coherence during exposure may differ from those underlying the inverse association between mean coherence and nausea severity across exposures.

The longitudinal analyses provided limited evidence that changes in visuomotor coherence were related to concurrent symptom severity. Within-exposure deviations in coherence were not significantly associated with nausea severity after accounting for exposure-specific dependence. Furthermore, the inverse association involving mean exposure coherence was sensitive to random-effects specification and was not statistically significant in the longitudinal model incorporating exposure-specific random intercepts, which provided substantially better model fit than the original specification. Thus, evidence for an inverse coherence–cybersickness relationship was strongest at the exposure level, and the present findings do not establish whether reductions in coupling during exposure are beneficial, detrimental, or independent of symptom development.

Collectively, these findings suggest that stronger sensorimotor coupling to conflicting sensory information is not necessarily maladaptive. When considered alongside previous vestibulomotor findings, they raise the possibility that the functional significance of sensorimotor coupling during multisensory conflict depends on the sensory modality, environmental context, and whether coupling reflects baseline characteristics or adjustments during exposure. Whether stronger visuomotor coherence facilitates accommodation to the virtual environment or emerges as a consequence of experiencing less cybersickness remains an important question for future research.

### Postural behaviour and cybersickness

In addition to visuomotor coupling, the present study examined whether postural sway differed between active and passive VR and whether postural behaviour was associated with cybersickness severity. Active control did not significantly influence AP-CoP RMS or its temporal progression. Neither condition exhibited a significant linear change in AP-CoP RMS over time, and additional analyses did not identify significant nonlinear or condition-dependent temporal patterns.

Despite the absence of significant condition effects, greater mean AP-CoP RMS across an exposure was associated with higher mean nausea severity. This finding is consistent with previous research linking greater postural sway to motion sickness susceptibility and severity (10,27–29) and is broadly consistent with postural instability theory, which proposes that difficulties maintaining stable postural control contribute to motion sickness development (14). However, greater postural sway does not necessarily indicate impaired postural stability, and the present findings do not establish that increased sway preceded or caused cybersickness. Greater sway could contribute to symptom development, emerge as a consequence of sickness, or reflect other sensorimotor characteristics associated with susceptibility. As observed for visuomotor coherence, the relationship between postural sway and nausea severity was sensitive to the analytical approach. Although the exposure-level analysis identified a significant positive association between mean AP-CoP RMS and mean FMS-N, the corresponding association involving mean exposure RMS in the longitudinal analysis was no longer statistically significant after incorporating exposure-specific random intercepts. Conversely, within-exposure deviations in RMS were positively associated with concurrent FMS-N in the exposure-adjusted model, but not in the original longitudinal specification. These findings provide evidence of an association between postural sway and nausea severity, although the robustness of this relationship and the relative contributions of differences across exposures and fluctuations within exposures remain uncertain.

Considered together, the visuomotor coherence and AP-CoP RMS findings suggest that different aspects of postural behaviour may provide complementary information about cybersickness. Coherence characterizes the consistency of the frequency-specific linear relationship between visual motion and postural responses, whereas AP-CoP RMS quantifies the overall magnitude of postural sway, reflecting the combined influence of sensory, motor, and biomechanical processes. Greater postural variability could arise from altered vestibular or somatosensory contributions, increased motor variability, or changes in postural control strategies. If this additional variability is unrelated to visual motion and occurs within the frequency range of interest, it could simultaneously increase overall postural sway and reduce visuomotor coherence without altering the magnitude of visually evoked postural responses. Consequently, the opposing associations of coherence and AP-CoP RMS with nausea severity may partly reflect a common source of postural variability, without necessarily involving changes in relative sensory weighting. Although coherence and sway were examined in separate models, and their interrelationship and independent contributions to cybersickness remain unknown, these findings highlight the importance of distinguishing the magnitude of postural movement from its organization relative to available sensory information. Successful accommodation to multisensory conflict may therefore involve maintaining consistent visually related postural responses while limiting postural variability unrelated to visual motion.

### Visuomotor coupling and active control

The concatenated spectral analysis revealed greater pooled visuomotor coherence during passive than active VR from 0.25 to 0.75 Hz, accompanied by higher gain at 0.25 and 0.50 Hz. These pooled findings suggest condition-dependent differences in both the consistency of postural responses to visual motion and the magnitude of these responses relative to the visual input. Although the longitudinal mixed-effects analysis did not identify a significant overall condition effect or Condition × Time interaction, the direction of the estimated condition difference was consistent with the pooled spectral findings.

Several mechanisms may account for the observed differences in visuomotor coupling. Greater coherence during passive VR may reflect more consistent coupling of postural responses to externally imposed visual motion, whereas the additional attentional and motor demands associated with actively regulating virtual self-motion may alter this relationship. Alternatively, motor commands and associated predictions of the sensory consequences of self-generated virtual movement may modify how visual information is processed and integrated for postural control. The predictability of visual motion may also differ between conditions, potentially influencing the organization of postural responses. However, differences in visual-motion dynamics, including the greater mean absolute acceleration observed during active VR, may also have contributed to the observed coherence and gain differences. Consequently, the pooled spectral differences cannot be attributed exclusively to the availability of active control but may reflect the combined influence of control-related processes and characteristics of the visual stimulus.

The distinction between the analytical approaches also warrants consideration. The virtual-motion and postural-response axes and the frequency range used in the longitudinal coherence analyses (0.25–1.00 Hz) were selected following inspection of the coherence spectra to focus on the signal pairing and frequencies at which visuomotor coupling was most prominent. Whereas the longitudinal analysis examined coherence averaged across this frequency range while accounting for participant-level and repeated-measure variability, the concatenated analysis characterized frequency-specific relationships in signals pooled across participants. Condition differences restricted to particular frequencies may therefore be less apparent when coherence is averaged across a broader frequency range. Furthermore, pooled coherence and participant-level coherence represent distinct estimates of visuomotor coupling, and differences in pooled spectra do not necessarily indicate consistent condition effects across individuals. These analyses therefore characterize different aspects of visuomotor coupling and should be interpreted accordingly. Given the data-informed selection of the signal pairing and frequency range, independent confirmation of these relationships would strengthen confidence in the findings.

Interestingly, the observed differences in pooled visuomotor coupling were not accompanied by statistically detectable differences in cybersickness severity between active and passive VR. This raises the possibility that condition-related differences in visuomotor coupling and differences associated with nausea severity may reflect distinct aspects of sensorimotor behaviour. Understanding the relevance of active control to cybersickness may therefore require consideration of both its influence on sensorimotor coupling and the broader sensory and task demands associated with regulating virtual self-motion.

### Active control and cybersickness

Active control has been proposed to reduce motion sickness by increasing the predictability of the sensory consequences associated with self-generated movement. Consistent with explanations of the driver–passenger effect (31), the ability to anticipate upcoming motion may reduce discrepancies between expected and experienced sensory information. Nevertheless, the present study found no significant differences between active and passive VR in peak nausea, peak oculomotor discomfort, SSQ scores, or longitudinal symptom progression. These findings are consistent with previous VR studies reporting that active control does not necessarily reduce cybersickness (32,33).

One possible explanation is that the availability of control does not necessarily translate into greater predictability or reduced multisensory conflict. In the present study, participants controlled their progression along a predefined virtual trajectory but could not alter the spatial path itself. Although participants could regulate their velocity and anticipate some of the visual consequences of their actions, the visually simulated self-motion remained inconsistent with vestibular and somatosensory information indicating an absence of corresponding physical locomotion. Thus, active control may have reduced discrepancies between expected and experienced visual motion without substantially resolving the discrepancies between sensory modalities. The extent to which active control mitigates cybersickness may therefore depend on which aspects of sensory conflict are reduced through interaction with the virtual environment.

The active condition also introduced task demands that were absent during passive exposure. Participants were required to regulate their velocity, monitor their position relative to a lead object, and continuously adjust their movement to follow it. These additional attentional and motor demands may have influenced participants’ ability to anticipate virtual motion and accommodate conflicting sensory information. Furthermore, active control produced significantly greater mean absolute acceleration than passive VR, indicating that the conditions differed not only in controllability but also in the dynamics of visually simulated self-motion. Greater acceleration may have increased the provocative nature of the visual stimulus, potentially counteracting benefits associated with increased predictability. Although the present design cannot establish whether additional task demands or differences in visual-motion dynamics offset potential benefits of active control, these competing influences may help explain why the availability of control alone does not reliably predict cybersickness outcomes.

The effectiveness with which participants exercised control may also be relevant to these relationships. Within the active condition, greater mean following distance was associated with higher peak cybersickness severity. However, this association was no longer statistically significant following exclusion of the participant with the greatest following distance, warranting cautious interpretation. Nevertheless, greater following distance could reflect difficulties anticipating or regulating virtual motion, potentially limiting the benefits of active control. Alternatively, participants experiencing greater sickness may have found the control task more difficult or deliberately modified their movement to manage their symptoms. Although the direction of this relationship cannot be established, these findings raise the possibility that how individuals exercise control, rather than simply whether control is available, may be relevant to cybersickness.

Active control also did not significantly influence subjective presence. However, presence scores were significantly lower during the second experimental session regardless of condition. This session effect may reflect changes in familiarity, novelty, engagement, or expectations following an initial exposure to the virtual environment, although these possibilities were not directly assessed. The absence of a significant condition effect suggests that the ability to regulate virtual self-motion did not necessarily translate into a greater subjective sense of being present within the virtual environment.

Collectively, these findings suggest that active control should not be considered an inherently protective factor against cybersickness. Rather, its potential benefits may depend on the extent to which control enhances the predictability of sensory consequences and facilitates effective regulation of virtual self-motion, relative to the additional attentional, motor, and sensory demands it introduces. Future research should distinguish the availability of control from the effectiveness with which it can be exercised, while independently manipulating visual-motion characteristics and control-related demands. Such an approach may help identify the conditions under which active control facilitates, rather than interferes with, accommodation to multisensory conflict.

### Limitations and future directions

Several limitations should be considered when interpreting these findings. First, although the sensitivity power analysis indicated that the sample of 22 participants provided sufficient power to detect moderate-to-large within-participant effects, the relatively modest sample size limited the precision of estimated condition effects and the ability to detect smaller differences between active and passive VR. Furthermore, the sensitivity power analysis was based on a paired-samples comparison and does not directly characterize the statistical power of the mixed-effects models. Although repeated measurements provided multiple observations per participant, the relatively small number of participants may have limited the stability and precision of estimates from more complex mixed-effects models, particularly those incorporating exposure-specific random effects. This limitation is relevant given that some associations between sensorimotor measures and nausea severity were sensitive to random-effects specification. Accordingly, nonsignificant condition effects should not be interpreted as demonstrating equivalence between conditions, and associations that were not consistent across plausible model specifications should be interpreted cautiously.

The observed associations between sensorimotor behaviour and cybersickness are correlational and do not establish whether differences in sensorimotor behaviour contribute to symptom development or emerge as a consequence of cybersickness. Although exposure-level analyses identified significant associations between mean visuomotor coherence, postural sway, and nausea severity, the corresponding longitudinal associations were sensitive to how dependence among repeated observations within exposures was accounted for. Furthermore, coherence and postural sway were examined in separate models, limiting conclusions regarding their interrelationship and independent contributions to cybersickness. The number of analyses conducted across multiple cybersickness outcomes, sensorimotor measures, and model specifications also increases the possibility of chance findings, particularly given that formal multiplicity adjustments were not applied across all analyses. The present findings should therefore be interpreted in the context of effect magnitude, estimation uncertainty, and consistency across complementary analyses rather than individual statistically significant results. Future studies with larger samples and prespecified analytical approaches are needed to establish the robustness of these relationships and examine the temporal and potentially causal relationships among visuomotor coupling, postural behaviour, and cybersickness.

Active and passive VR differed not only in the availability of control but also in the resulting motion dynamics and task demands. Participants regulated their velocity during active VR, whereas passive exposure followed a predefined velocity profile. Consequently, the present design cannot isolate the effects of controllability or predictability from differences in visual-motion exposure, attentional engagement, or motor demands. Furthermore, perceived control, motion predictability, and task-related workload were not directly quantified, limiting the ability to identify mechanisms through which active control may influence sensorimotor behaviour and cybersickness. Future studies could employ a yoked experimental design in which motion trajectories generated during active VR are replayed during passive VR, allowing visual-motion characteristics to be matched across conditions while minimizing systematic exposure-order effects. Independently manipulating predictability and control-related demands may further clarify the conditions under which active control facilitates accommodation to multisensory conflict.

Four exposures were terminated early by two participants who experienced elevated nausea. Although all available observations were retained, early termination may have resulted in the underrepresentation of more symptomatic individuals at later time points. Because exposure termination was related to symptom severity, missing observations may not have occurred independently of cybersickness development. The primary longitudinal FMS-N model also exhibited a near-singular exposure-level random-effects covariance structure, and its population-level predictions differed substantially from the observed symptom trajectories. Although sensitivity analyses using an alternative covariance structure and excluding participants who terminated exposure early yielded consistent conclusions regarding the absence of a statistically significant Condition × Time interaction, caution is warranted when interpreting the estimated nausea trajectories. Furthermore, exposure-level averages were calculated using available observations and therefore did not necessarily represent equivalent exposure durations across participants. Differences in exposure duration may have influenced the observed associations between mean sensorimotor measures and nausea severity.

Several considerations also apply to the frequency-domain analyses. The data-informed selection of the signal pairing and frequency range warrants independent confirmation, and the concatenated spectral analyses cannot establish whether pooled condition differences were consistent across participants. Furthermore, the use of 2-minute analysis windows may have obscured more rapid changes in sensorimotor coupling or postural behaviour associated with symptom development. Future work could investigate the temporal and frequency-specific characteristics of visuomotor coupling using analytical approaches that balance spectral estimation reliability with temporal resolution.

Additionally, virtual observer position was used as a proxy for visually specified self-motion and does not directly characterize the optic flow experienced by participants. Future research incorporating direct measures of optic flow may provide a more comprehensive characterization of the visual information contributing to postural responses during VR.

Finally, visuomotor coherence and gain characterize relationships between simulated self-motion and postural responses but do not directly quantify sensory weighting. Greater coherence may reflect stronger visually evoked postural responses, reduced postural variability unrelated to visual motion, or a combination of these processes. Similarly, overall postural sway reflects the combined influence of sensory, motor, and biomechanical processes and cannot be attributed exclusively to changes in sensory contributions. Because vestibulomotor coupling was not measured concurrently with visuomotor coupling, interpretations involving relative visual and vestibular weighting remain speculative. Future research combining visual and vestibular perturbations during VR exposure, alongside analyses that distinguish visually related postural responses from other sources of postural variability, could help clarify the mechanisms underlying these associations. Such approaches may determine whether successful accommodation to multisensory conflict depends on the relative weighting of sensory information, the organization of motor responses, or interactions between these processes.

## Conclusion

Active control altered virtual-motion dynamics but did not produce statistically detectable reductions in cybersickness. Although pooled spectral analyses revealed greater visuomotor coherence and gain at selected frequencies during passive VR, longitudinal analyses identified no significant condition differences in visuomotor coherence or postural sway, or in their temporal progression. Contrary to our initial hypothesis, greater mean visuomotor coherence was associated with lower mean nausea severity, whereas greater mean postural sway was associated with higher nausea severity in exposure-level analyses. However, the corresponding longitudinal associations were sensitive to model specification, warranting cautious interpretation. Together, these findings raise the possibility that accommodation to multisensory conflict during VR may depend not only on the magnitude of postural sway but also on how postural responses are organized relative to available sensory information. Rather than necessarily reflecting a maladaptive influence of conflicting visual information, stronger visuomotor coherence may reflect a more effective organization of sensorimotor behaviour within the altered sensory environment. Future research examining visual and vestibular contributions to postural control concurrently, while distinguishing sensory contributions from other sources of postural variability, may help clarify the mechanisms underlying cybersickness susceptibility and development.

## Data Availability

The data and analysis code supporting the findings of this study are available in a publicly accessible Zenodo repository https://zenodo.org/records/24957853.

## Disclosures and Disclaimers

The authors have no disclosures or disclaimers to declare.

## Author Contributions

MHG developed the main concept and theoretical framework of the project. MHG designed and conducted the experiment, analyzed the data, and led the writing of the manuscript. MBC secured funding and provided oversight of the project’s direction and planning. Both authors contributed critical feedback and helped shape the research, analysis, and manuscript.

